# PertRake: Calibrated Poisson raking enables efficient single-cell perturbation prediction

**DOI:** 10.64898/2026.12.13.773759

**Authors:** Xiandi Jiang, Yi Shen, Guangshuo Cao, Cong Feng, Ming Chen

## Abstract

Predicting how individual cells respond to chemical perturbations is essential for studying drug mechanisms and untested contexts. Because single-cell sequencing is destructive, treated and control profiles are unpaired, sparse, and noisy, so single networks modeling population shifts and cell distributions simultaneously often trail simple baselines or distort count variance. Yet most chemical exposures remodel gene expression atop existing control co-expression, while population aggregation sharply reduces undersampling noise. Here we present PertRake, which decouples prediction through an explicit population target: a neural anchor predicts treated gene proportions, while a variational autoencoder maps matched control cells onto smooth positive baselines. Calibrated Poisson iterative proportional fitting with empirical library size sampling then adjusts these cells to the target proportions, preserving native co-expression and droplet overdispersion. Across 13,630 Tahoe-100M test conditions covering unseen combinations, cell lines, drugs, and doubly unseen pairs, PertRake ranks first on all four tasks with a compact architecture and fast inference, surpassing larger and slower deep baselines. Even pairing linear ridge regression with Poisson raking outperforms every tested deep baseline, underscoring the strength of calibrated raking. PertRake also recovers single-cell heterogeneity, cell cycle shifts, and pathway differences across cell lines, and generalizes on external datasets.

## 1. Introduction

Predicting how individual cells respond transcriptionally to genetic and chemical perturbations is important for elucidating cellular mechanisms, mapping differences in treatment sensitivity across cell types, and building predictive models of cellular behavior ^1–3^. Large-scale perturbation datasets have expanded rapidly from bulk L1000 profiles ^4^ to single-cell atlases such as sci-Plex3 ^5^, scPerturb ^6^, and Tahoe-100M ^7^. For chemical perturbations, these resources show that the same compound often triggers distinct transcriptional programs across cell lines and doses. Because the combinatorial space of compounds, doses, and cellular backgrounds far exceeds experimental capacity, reliable computational prediction is needed. At the same time, single-cell RNA sequencing (scRNA-seq) is destructive, so treated and control observations are unpaired ^8,9^, and high sparsity and technical sampling noise further complicate modeling ^10^.

Existing deep learning methods for unpaired perturbation prediction broadly fall into three groups. First, latent-space and disentangled autoencoder models, such as scGen ^11^, CPA ^12^, chemCPA ^13^, biolord ^14^, GEARS ^15^, PRnet ^16^, and PerturbNet ^17^, encode perturbations as shifts or conditional decoders in learned latent spaces. Second, optimal transport and conditional flow matching approaches, including CellOT ^9^, Conditional Monge Gap ^18^, and CellFlow ^19^, directly learn continuous maps between control and treated cell distributions. More recently, pretrained foundation and set transformer architectures, such as scGPT ^20^ and STATE ^21^, have sought to learn perturbation effects across large single-cell corpora. However, recent benchmarks have shown that deep generative models often fail to outperform simple baselines on average expression changes or generalization to unseen contexts ^22,23^. Theoretical work on measurement noise scaling further suggests that single-cell undersampling limits what models can learn directly from individual cells ^24^. A major reason for this difficulty is that single networks are asked to learn both population average shifts and sparse single-cell distributions at once, despite their very different signal and noise levels, which can degrade mean accuracy or distort single-cell variance.

To address this limitation, we introduce PertRake, a framework grounded in a biological regularity of short chemical exposures: cells typically do not form new lineages, but remodel gene expression atop the co-expression structure already present in control cells. PertRake exploits this structure by separating prediction into two stages linked by an explicit population target. First, a neural anchor predicts treated gene proportions at the aggregated pool level, where averaging across cells sharply reduces single-cell undersampling noise. Second, a variational autoencoder trained on control cells maps matched baseline profiles onto smooth positive proportions, preserving cellular heterogeneity while allowing silent genes to scale up. Calibrated Poisson iterative proportional fitting ^25^ with empirical library size sampling then adjusts these profiles into counts per 10,000 (CP10K) single-cell profiles, retaining native co-expression and cell cycle geometry while reproducing droplet overdispersion ^26,27^. Decoupling the two stages simplifies each task and makes prediction errors directly diagnosable.

To evaluate PertRake systematically, we constructed a dual-axis holdout benchmark from Tahoe-100M ^7^ spanning 48 cancer cell lines, 353 deduplicated drug parents, and three concentrations, comprising 29,726 training conditions and 13,630 test conditions across unseen combinations, unseen cell lines, unseen drugs, and doubly unseen pairs, complemented by three external datasets: sci-Plex3 ^5^, OP3 ^28^, and MIX-Seq ^29^. Across all four Tahoe-100M tasks, PertRake ranked first over deterministic and deep learning baselines, substantially reducing expression errors while maintaining calibrated single-cell counts, cell cycle shifts, transcription factor activities, and mechanism-specific pathway responses across unseen cell lines. Notably, even pairing linear ridge regression with Poisson raking surpassed every tested deep baseline. Because PertRake combines a compact parameter footprint with millisecond inference, it supports rapid virtual compound screening, transfers effectively from limited training panels, and generalizes when retrained across sequencing platforms and primary human immune cells.

## 2. Results

### 2.1 Overview of the PertRake framework

PertRake models single-cell chemical perturbation responses in two stages coupled by a target gene proportion vector 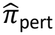 across 14,000 genes selected on the training set (Fig. 1). Here 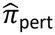 represents the expected population-level relative transcript abundance after treatment, with nonnegative entries summing to one such that scaling by *10^4^* yields the mean CP10K expression profile. At inference, the model requires only the matched DMSO control cell pool of the target cell line, 2D ECFP4 count fingerprints ^30^, and compound dose to generate calibrated single-cell CP10K profiles.

**Fig. 1.**
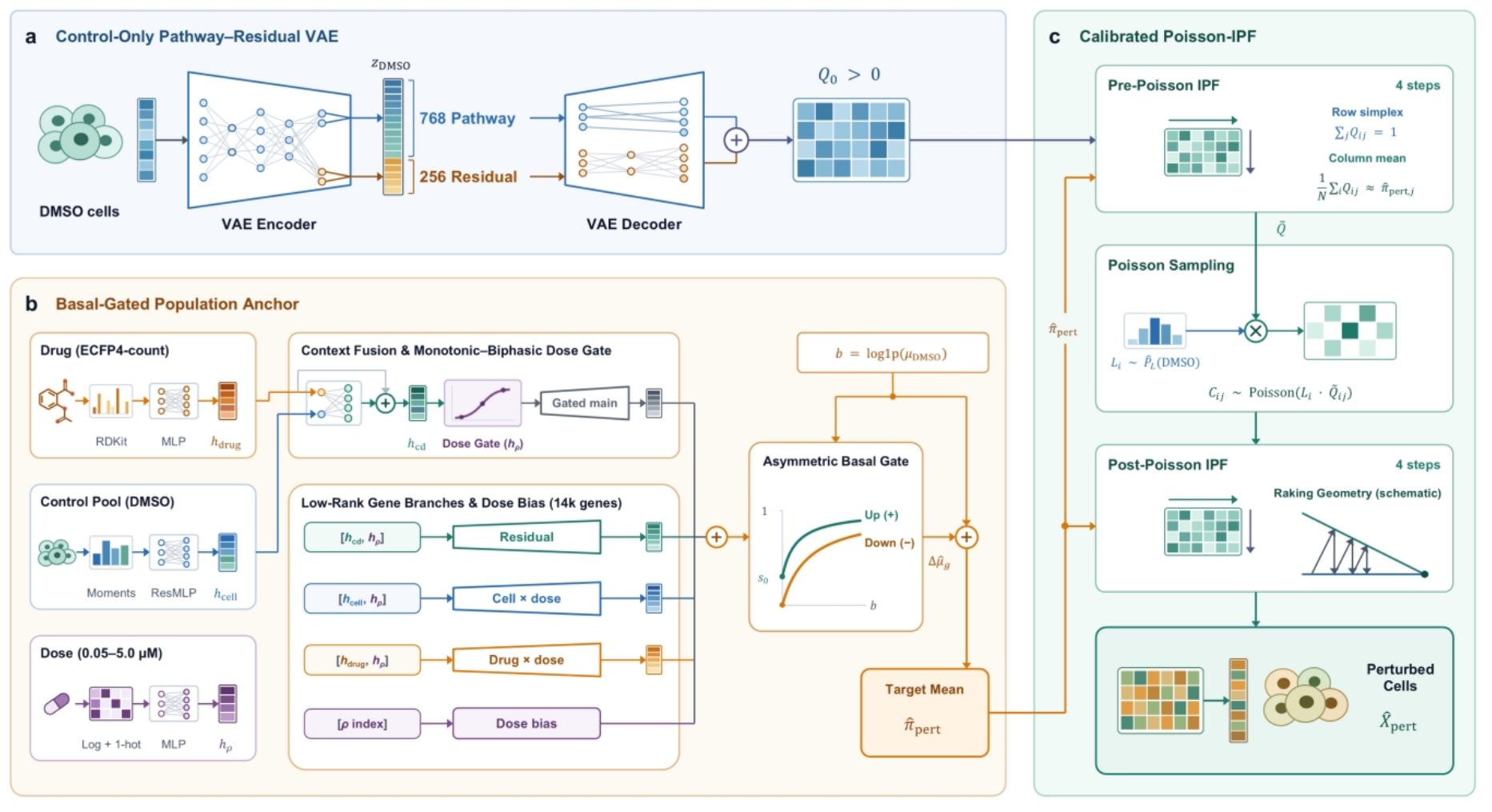
PertRake decouples population anchoring from Poisson raking across 14,000 genes. Overview of the PertRake two-stage framework on the Tahoe-100M chemical perturbation atlas across three concentrations (0.05, 0.5, and 5.0 µM). **a**, Control pathway and residual VAE (PertRake VAE), trained solely on training DMSO control cells. A factorized encoder maps log1p CP10K profiles into 768 pathway latents and 256 residual latents, and a sparse masked decoder built from Reactome and MSigDB C3 modules outputs strictly positive baseline proportions *Q_0_* > *0*. **b**, Basal-gated population anchor. The network integrates chiral ECFP4 compound fingerprints (*h*_drug_), matched DMSO control summaries (*h*_cell_), and dose embeddings (*h_ρ_*) through a context interaction block (*h_cd_*) and a dose gate into four low-rank branches, followed by an asymmetric basal gate and simplex normalization to predict treated gene proportions 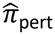. **c**, Calibrated Poisson iterative proportional fitting (Poisson-IPF) readout with no learnable parameters. Given *Q_0_* and 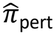, four raking iterations align column means and row sums to form 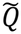, Poisson sampling draws counts from the empirical DMSO library size distribution *L*_*i*_, and four post-sampling raking iterations rescale counts to output 256 calibrated single-cell CP10K profiles 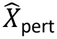.

The framework consists of three modular components (Methods). First, a control pathway and residual VAE, denoted PertRake VAE, is trained solely on DMSO control cells (Fig. 1a). It pairs a factorized encoder with a sparse binary decoder mask constructed from Reactome ^31^ and MSigDB C3 target modules ^32^. Acting as a structured bottleneck regularizer, this model outputs strictly positive baseline gene proportions *Q_0_* > *0*. This smooth support preserves cellular heterogeneity while preventing abundant exact zeros in raw control matrices from locking silent genes at zero during multiplicative scaling.

Second, a population anchor with asymmetric basal gating combines compound fingerprints, control pool summaries, and dose features in population space to predict 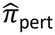 (Fig. 1b). Its basal gate maintains a positive floor for upregulation so that silent genes can be induced, while tapering downregulation toward zero as basal expression vanishes to avoid unphysical negative shifts.

Third, a calibrated Poisson iterative proportional fitting (Poisson-IPF) readout introduces no learnable parameters and executes three fixed stages ^25^ (Fig. 1c). Four iterations of raking before sampling first align gene column means and cell row sums to form 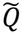. Discrete Poisson sampling then draws sequencing depths *L*_*i*_ from the empirical DMSO library size distribution of the target cell line, followed by row normalization. Finally, four iterations of raking after sampling impute empty columns on the first pass and rescale by *10^4^* to output 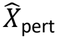 while curbing sampling drift.

### 2.2 PertRake accurately predicts single-cell drug responses on Tahoe-100M

To evaluate perturbation prediction across unseen biological and chemical contexts, we built a dual-axis holdout benchmark from Tahoe-100M ^7^ (Fig. 2a, Table 1). After quality filtering, the benchmark encompassed 92.3 million treated cells across 48 cancer cell lines spanning 13 organs (including lung A549, colorectal SW480, pancreatic PANC-1, melanoma LOX-IMVI, and brain H4) and 353 deduplicated drug parents covering diverse mechanisms (such as the kinase inhibitors Trametinib and Palbociclib, the proteasome inhibitor Ixazomib citrate, the HDAC inhibitor Panobinostat, and the cytotoxic agent Idarubicin), profiled at 0.05, 0.5, and 5.0 µM. Partitioning both cell lines and drug parents into disjoint training, validation, and test splits yielded 29,726 training conditions comprising 48.3 million treated and 1.65 million DMSO control cells, alongside 13,630 test conditions comprising 22.3 million treated cells across four extrapolation tasks: *Combo, New line, New drug*, and *Double new*.

**Fig. 2.**
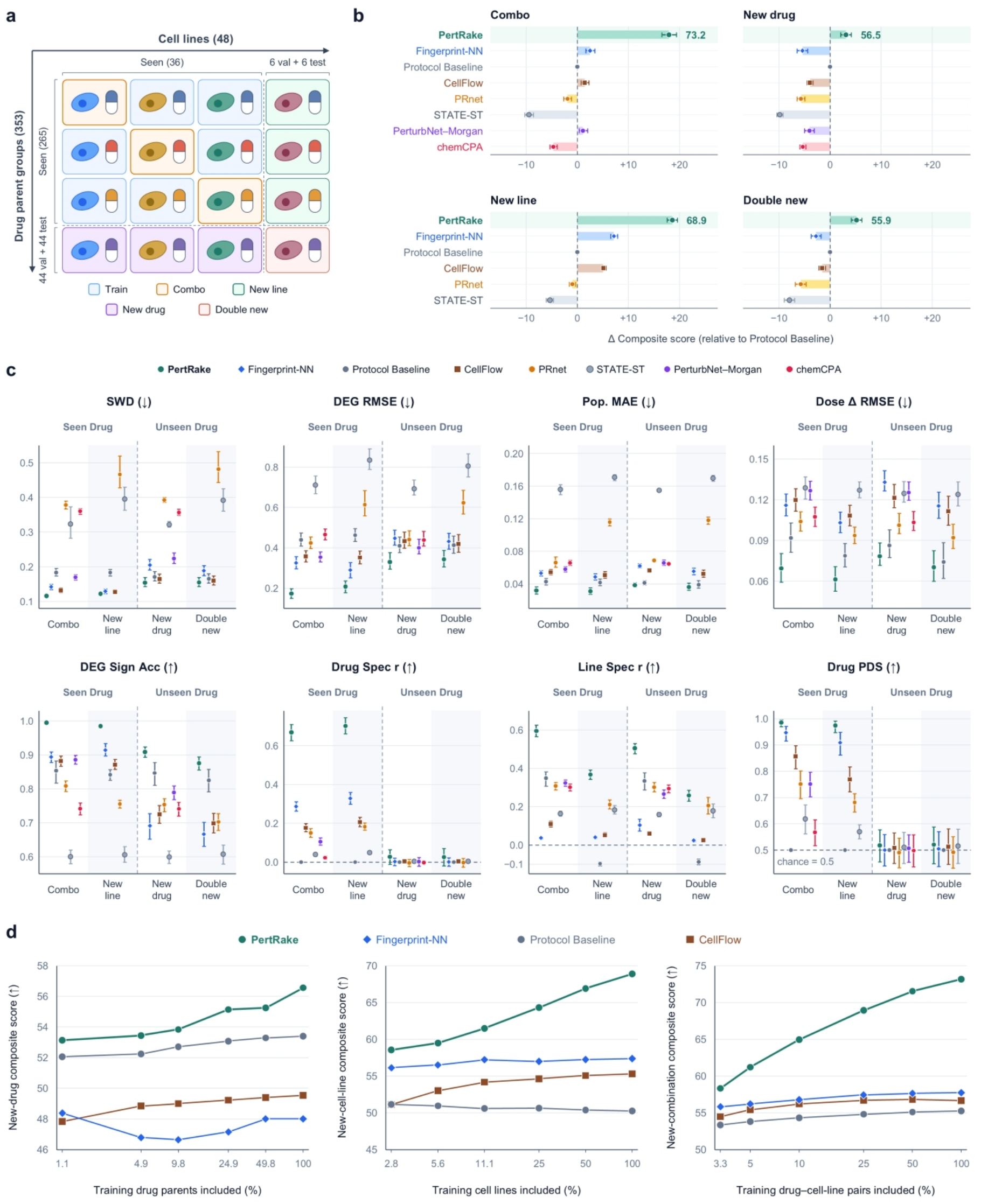
Benchmark performance and data scaling of PertRake on Tahoe-100M. **a**, Dual-axis holdout design partitioning 48 cancer cell lines (36 train, 6 validation, 6 test) and 353 deduplicated drug parents (265 train, 44 validation, 44 test) across three doses into 13,630 test conditions covering *Combo* (*n* = *1,322*), *New line* (*n* = *5,762*), *New drug* (*n* = *5,562*), and *Double new* (*n* = *984*). **b**, Paired gains in the 0–100 composite score relative to Protocol Baseline across all four tasks. Teal labels indicate PertRake absolute scores. Learned models aggregate three training seeds and three sampling draws per condition, with bars and dots showing three-seed means and error bars showing 95% confidence intervals from 2,000 paired cluster bootstrap resamples. Across-seed standard deviations are reported in Supplementary Table 1. PerturbNet–Morgan and chemCPA are evaluated on seen cell lines only. **c**, Breakdown across all eight benchmark metrics, showing error and distributional metrics (top) and sign accuracy, specificity correlations, and Drug PDS (bottom). Dashed lines mark the 0.50 chance level, and error bars show 95% paired cluster bootstrap confidence intervals. **d**, Composite score scaling across nested training subsets varying drug parents (left), cell lines with both PertRake VAE and the anchor retrained per subset (middle), and drug and cell line pairs (right). Curves compare PertRake (seed 42) against deterministic baselines and CellFlow selected per subset on validation data.

**Table 1.** Overview of sequencing platforms, gene axes, and holdout splits across the primary and external benchmarks.

| **Dataset** | **Platform and biological system** | **Modeled gene axis** | **Train / validation / test split** | **Evaluation tasks and test conditions** |
|---|---|---|---|---|
| Tahoe-100M<sup>7</sup> (primary) | Cancer cell line chemical atlas (48 lines × 353 parents × 3 doses) | 14,000 (10,000 HVG + 4,000 DEG) | Cell lines 36 / 6 / 6; parents 265 / 44 / 44 (29,726 train) | Combo 1,322, New line 5,762, New drug 5,562, Double new 984 (13,630 total) |
| sci-Plex3<sup>5</sup> | 3’ sci-RNA-seq multi-dose cancer lines | Train 2,000 HVG | 658,804 train cells; strict drug parent holdout | New drug 108 conditions |
| OP3<sup>28</sup> | 10x Genomics primary human PBMCs | Train 2,000 HVG | 143 drug parents split 107 / 18 / 18 | New drug 379 conditions |
| MIX-Seq<sup>29</sup> | 10x Genomics multiplexed cancer lines (12 drugs) | Train 2,000 HVG | 159 cell lines split 119 / 20 / 20 | New line 118 conditions (110 valid ranking pairs) |

Model training, PertRake VAE fitting, feature standardization, and evaluation PCA were restricted to the training split, and all methods received matched DMSO control cells at inference. Each learned model was evaluated across three training seeds and three independent draws of 256 cells per condition, with 95% confidence intervals estimated by paired cluster bootstrap. We compared PertRake against two deterministic baselines, Protocol Baseline and Fingerprint-NN, and five deep learning baselines: CellFlow ^19^, PerturbNet–Morgan ^17^, PRnet ^16^, chemCPA ^13^, and STATE-ST ^21^ (Table 2). Because PerturbNet–Morgan and chemCPA rely on discrete training line indices, both were evaluated on seen cell lines only.

**Table 2.** Summary of modeling paradigms, drug representations, parameter counts, A800 latency, and software versions.

| **Method** | **Core modeling approach** | **Drug input representation** | **Unseen cell lines** | **Parameter count** | **A800 latency per condition (ms)** | **Version / setting** |
|---|---|---|---|---|---|---|
| PertRake | Population anchor + [4, 4] Poisson-IPF | 2,048-dim chiral ECFP4 counts (log1p) | Supported | Anchor 14.96M (13.35M active) + frozen VAE 7.40M + readout 0 (22.36M stored / 20.75M active) | 2.56 (cached) / 3.46–4.18 (cold start)* | This study |
| CellFlow<sup>19</sup> | 14,000-gene conditional flow matching (8-step Heun ODE) | 2,048-bit binary ECFP4 | Supported | 35.35M | 63.63 | cellflow-tools 0.0.9 / 03bff12e |
| PerturbNet–Morgan<sup>17</sup> | scVI + conditional normalizing flow | 1,024-bit binary FCFP4/Morgan | Seen lines only | 12.82M (7.39M + 5.43M) | 12.19 | commit e1375b2 |
| PRnet<sup>16</sup> | Dose-scaled perturbation autoencoder | 1,024-bit binary FCFP4 | Supported | 10.99M | 10.75 | commit f19174b |
| chemCPA<sup>13</sup> | Adversarial disentangled conditional autoencoder | RDKit physicochemical descriptors | Seen lines only | 11.50M | 10.02 | commit 43e830e |
| STATE-ST<sup>21</sup> | 4-layer cell-set transformer (from scratch) | 1,024-bit binary FCFP4 | Supported | 29.30M trainable (45.68M inference total) | 11.04 | commit 9bbfe78 |
| Protocol Baseline | Training dose-matched mean shift + matched DMSO control pool | None | Supported | 0 | N/A | Deterministic baseline |
| Fingerprint-NN | Tanimoto nearest training drug shift transfer | 1,024-bit binary FCFP4 | Supported | 0 | N/A | Deterministic baseline |

\*Note: Synchronous single-GPU A800 medians at batch size 1 generating 256 cells over 14,000 genes; full details in Methods 4.16 and Supplementary Note 3.

We first summarized overall performance using an eight-metric 0–100 composite score (Fig. 2b; weights in Table 3, full results in Supplementary Table 1). This score allocates 10% each to Population MAE and DEG RMSE, 15% each to 64D PCA SWD and ΔDose RMSE, 5% each to Sign Acc and Drug PDS, and 40% combined to drug and cell line specificity, shifted toward line specificity on *New line* and drug specificity on *New drug*. PertRake ranked first across all four tasks, scoring 73.2 on *Combo*, 68.9 on *New line*, 56.5 on *New drug*, and 55.9 on *Double new*, for a four-task average of 63.62 ± 0.05. This represents a clear lead over Protocol Baseline at 52.41, Fingerprint-NN at 52.79, and the strongest deep baseline, CellFlow, at 52.68. Extending STATE-ST training to 96k steps still left it below Protocol Baseline (Extended Data Fig. 1c). Consistent with earlier benchmarks ^22^, every competing deep model and nearest neighbor baseline trailed Protocol Baseline on both unseen drug tasks, whereas PertRake maintained positive gains across all four tasks.

**Table 3.** Eight-metric scoring functions and four-task composite weights.

| **Metric** | **Direction** | **Score mapping** *S<sub>m</sub>* | **Combo** | **New line** | **New drug** | **Double new** |
|---|---|---|---|---|---|---|
| Population MAE | ↓ | $\frac{100B}{B + E}$ | 10 | 10 | 10 | 10 |
| 64D PCA SWD | ↓ | $\frac{100B}{B + E}$ | 15 | 15 | 15 | 15 |
| DEG RMSE | ↓ | $\frac{100B}{B + E}$ | 10 | 10 | 10 | 10 |
| ΔDose RMSE | ↓ | $\frac{100B}{B + E}$ | 15 | 15 | 15 | 15 |
| Sign Acc | ↑ | *100v* | 5 | 5 | 5 | 5 |
| Drug Spec r | ↑ | *50*(*1* + *r*) | 20 | 10 | 30 | 20 |
| Line Spec r | ↑ | *50*(*1* + *r*) | 20 | 30 | 10 | 20 |
| Drug PDS | ↑ | *100v* | 5 | 5 | 5 | 5 |

Examining the eight individual metrics separated strong generalization from a common limitation on unseen drugs (Fig. 2c). On *Combo* and *New line*, PertRake led every metric, roughly halving top-50 DEG RMSE relative to Protocol Baseline to 0.173 and 0.208 log1p CP10K while achieving the lowest single-cell SWD and Drug PDS above 0.97. On *New drug* and *Double new*, PertRake continued to lead in expression error, directional accuracy, and single-cell SWD, and improved cell line specificity on *New drug*. Across all tested models, however, drug specificity on unseen drugs remained near zero and Drug PDS stayed close to the 0.50 random baseline. Consistent with recent single-cell perturbation benchmarks showing limited generalization to novel small molecules ^23,28^, this result indicates that 2D chemical fingerprints alone cannot reliably distinguish the specific transcriptional identity of unseen compounds.

Controlled comparisons confirmed that decoupling the two stages drives these gains across loss functions, fingerprint formats, and sample sizes (Extended Data Fig. 2). Training with only the base regression loss scored 62.18, matching binary ECFP4 or FCFP4 fingerprints yielded 63.5, and even replacing the neural anchor with linear ridge regression scored 58.99, already outperforming every end-to-end deep baseline across all four tasks. In a larger sample control at *N* = *2,048* cells, PertRake kept clear leads on DEG RMSE and specificity even after giving CellFlow equivalent variance reduction (Extended Data Fig. 2c–f). We also tested how performance scales with training diversity by subsampling drug parents, cell lines, and drug and line pairs (Fig. 2d). PertRake improved smoothly along all three axes and led every subset over deterministic baselines and CellFlow. Even when trained on a single colorectal cancer cell line (SW480), with both PertRake VAE and the anchor retrained on that line, PertRake outperformed CellFlow and Fingerprint-NN trained on all 36 lines on unseen cell lines.

Finally, we compared model size and runtime efficiency (Extended Data Fig. 1a–b). PertRake stores 22.36M parameters with 20.75M active at inference, combining 14.96M parameters in the anchor, of which 13.35M are active, 7.40M in the frozen PertRake VAE, and zero parameters in the readout. This footprint is smaller than CellFlow at 35.35M and STATE-ST at 45.68M. On an idle A800 GPU at batch size 1, median inference time was 2.56 ms per condition with cached *Q_0_* and 3.46–4.18 ms from raw DMSO control cells, running 15–25× faster than CellFlow at 63.63 ms and faster than all other deep baselines. In a pseudobulk comparison against the 8B public model google/cellgemma-e4b ^33^ on shared genes, PertRake led across *Combo, New line*, and *New drug*, while CellGemma held small edges on *Double new* consistent with its Tahoe-100M training overlap (Extended Data Fig. 3).

### 2.3 PertRake generalizes consistently across held-out cell lines, doses, and unseen drugs

We next evaluated performance on each of the six test cell lines individually (Fig. 3a). PertRake ranked first on every cell line in both *New line* and *Double new* for DEG RMSE and single-cell SWD, showing consistent generalization across diverse cellular backgrounds.

**Fig. 3.**
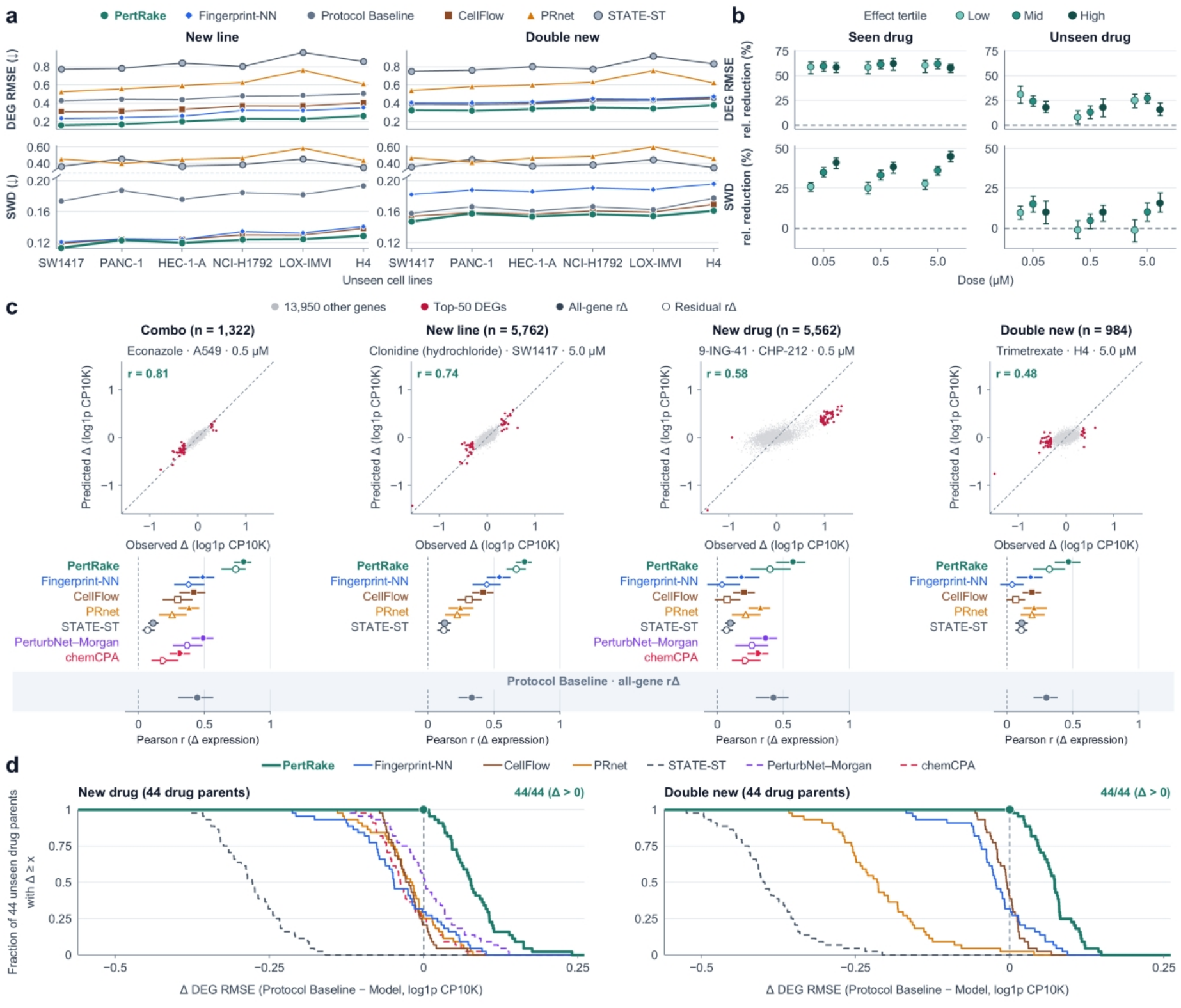
Generalization across held-out cell lines, doses, perturbation strengths, and unseen drug parents. **a**, Performance across each of the six held-out test cell lines on *New line* (left) and *Double new* (right), showing DEG RMSE (top) and single-cell SWD (bottom). **b**, Relative percent reductions in DEG RMSE (top) and SWD (bottom) for PertRake compared with Protocol Baseline, grouped by drug visibility, dose, and split-half observed effect tertile. Dots represent point estimates, error bars indicate 95% condition bootstrap confidence intervals, and dashed lines mark zero change. **c**, Representative predicted and observed log shift scatter plots across all 14,000 genes (top), highlighting top 50 differentially expressed genes in red and remaining genes in gray. Summary forest plots (bottom) show median genome-wide Pearson correlations *r*_Δ_ (filled symbols) and residual correlations after subtracting training context and dose averages (open symbols), with interquartile range bars across all 13,630 conditions. **d**, Complementary cumulative distribution functions of parent-averaged DEG RMSE improvements over Protocol Baseline (*Δ* > *0* favors the model) across all 44 held-out drug parents on *New drug* (left) and *Double new* (right).

We next grouped test conditions by drug visibility, dose, and observed perturbation strength, using split-half effect tertiles, to measure relative error reductions over Protocol Baseline (Fig. 3b). For seen drugs, PertRake reduced DEG RMSE by roughly 60% across all dose and strength groups, while single-cell SWD reductions widened steadily from weak to strong perturbations, reaching up to 45%. For unseen drugs, DEG RMSE improved across all nine groups by 8%–31%; single-cell SWD lagged slightly by about 1% in weak higher-dose groups before turning into a 10%–16% reduction under strong perturbations.

To test whether these gains extend beyond top differentially expressed genes, we computed log shift correlations across all 14,000 genes along with residual correlations after subtracting average shifts for the same training cell line and dose (Fig. 3c). Across the four tasks, PertRake achieved median genome-wide correlations *r*_Δ_ ranging from 0.467 on *Double new* to 0.797 on *Combo*, exceeding the strongest competitor in each task by 0.15–0.31. Median residual correlations remained substantial at 0.322 to 0.735, showing that predictions capture effects beyond generic training averages, although unseen drug residuals may still reflect shared stress responses across compounds. Evaluating average DEG RMSE changes for each of the 44 test drug parents individually showed that PertRake improved over Protocol Baseline on 44 of 44 parents in both *New drug* and *Double new*, compared with at most 24 of 44 for competing deep models (Fig. 3d).

### 2.4 Component ablations and single-cell count calibration

To isolate the contribution of each component, we sequentially removed or replaced core modules across all four tasks (Fig. 4a). Replacing the learned anchor with the baseline mean cut the *Combo* composite score by 17.5 points and more than doubled DEG RMSE, showing that expression accuracy rests primarily on the anchor. Removing the asymmetric basal gate had little effect on *New drug* but lowered *New line* cell line specificity from 0.367 to 0.304 due to excessive repression of lowly expressed genes. Omitting Poisson resampling inflated single-cell SWD more than threefold despite matching population means. Removing Post-IPF left SWD nearly unchanged, but sampling drift noticeably degraded *Double new* dose step accuracy and cell line specificity.

**Fig. 4.**
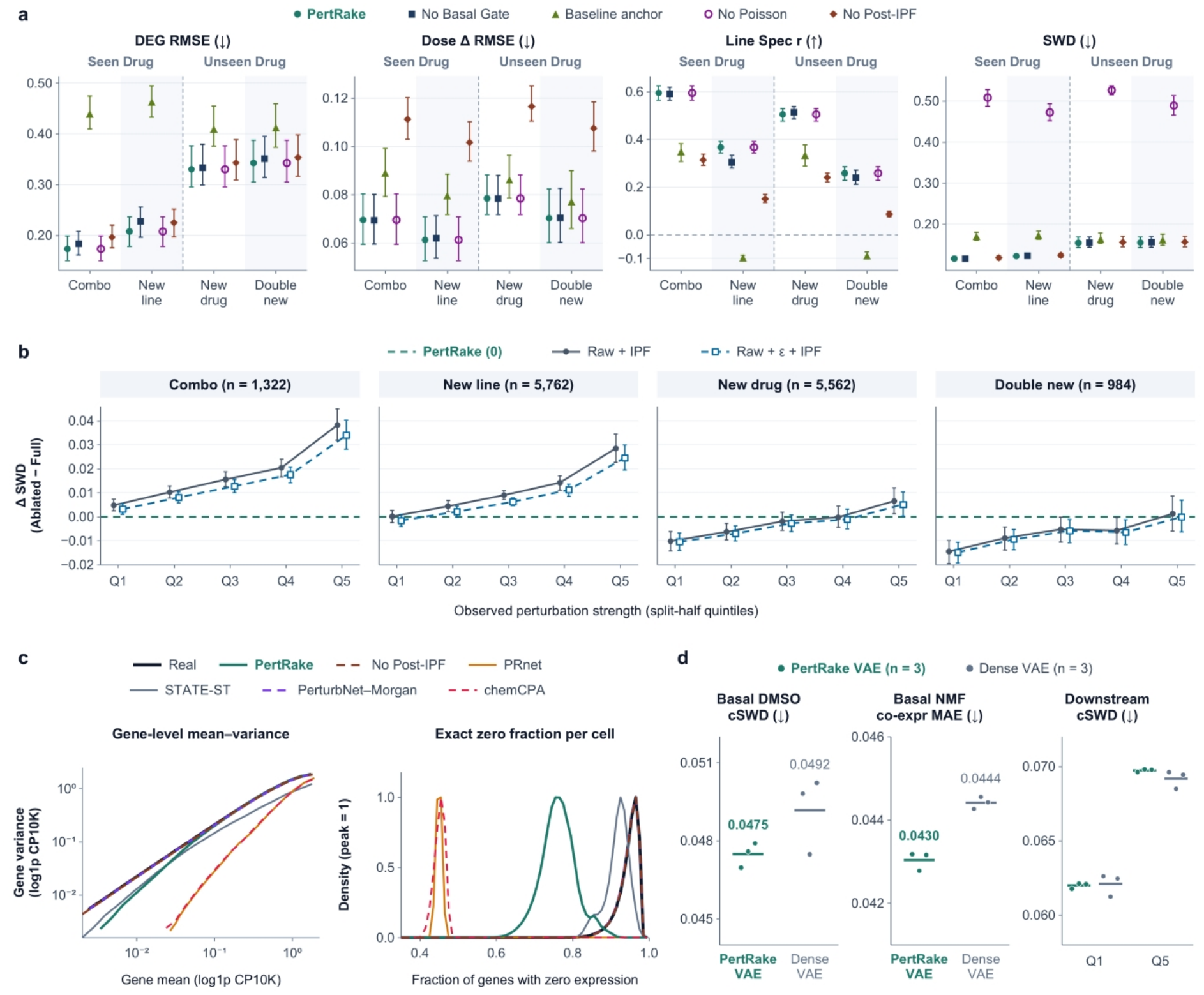
Component ablations, control VAE support, and single-cell count calibration. **a**, Component ablations across all four tasks on DEG RMSE, ΔDose RMSE, Line Spec r, and SWD, comparing full PertRake against variants removing the basal gate, learned anchor, Poisson sampling, or post-sampling raking. Error bars show 95% paired cluster bootstrap confidence intervals. **b**, Paired distributional penalty *Δ*SWD = SWD_Ablated_ − SWD_Full_ when replacing PertRake VAE support *Q_0_* with sparse raw DMSO controls across split-half perturbation quintiles (Q1–Q5). Curves compare Raw + IPF (filled gray circles) and Raw + ε + IPF with *ε* = *10*^−*6*^ (open blue squares), with 95% condition bootstrap confidence intervals. **c**, Single-cell count calibration across 5,562 *New drug* conditions, comparing binned gene mean and variance curves on the log1p CP10K scale (left) and normalized density distributions of exact zero proportions (right). Matched CP10K count bins and unbinned gene variance errors are shown in Extended Data Fig. 4. **d**, Comparison of PertRake VAE (*n* = *3* seeds) and parameter-matched Dense VAE (*n* = *3* seeds) on independent non-Reactome and non-C3 metrics. Points represent individual models and horizontal bars indicate group means. Full results across all 16 models including Random VAE controls appear in Extended Data Fig. 5.

We next examined the role and limits of PertRake VAE by comparing full PertRake with raw control readouts, namely Raw + IPF and Raw + ε + IPF, across observed perturbation strength quintiles Q1–Q5 (Fig. 4b). Sharing the same trained anchor, raw control readouts scored 63.48 and 63.53 overall, close to full PertRake at 63.62, but single-cell SWD diverged clearly between seen and unseen drugs. On seen drugs, smooth positive support *Q_0_* > *0* clearly reduced SWD on *Combo* and *New line*, with the largest reductions of 0.031–0.037 on strong Q5 perturbations. On unseen drugs, however, PertRake VAE did not help on average: raw controls stayed ahead by 0.002–0.014 across mild and moderate perturbations in Q1–Q3 on *New drug* and Q1–Q4 on *Double new*, while *Q_0_* yielded a small net gain only in Q5 on *New drug* and matched raw controls in Q5 on *Double new*. When unseen drug predictions are conservative and true perturbation effects are weak, DMSO control cells already lie close to the treated state. Removing PertRake VAE from both the anchor and readout still scored 62.36 ± 0.09 (Extended Data Fig. 2a–b), confirming that PertRake’s core lead over deep baselines comes from decoupled raking. Retaining PertRake VAE nonetheless adds practical value in robustness and interpretability: by denoising sparse baseline counts into a compact low-dimensional representation and smooth positive support, it filters technical noise while preserving informative cellular variation, improving context encoding on unseen cell lines and stability under strong perturbations.

We also tested whether generated counts reproduce real single-cell statistical properties by examining gene mean and variance scaling and exact CP10K count bins (Fig. 4c). Across *New drug* conditions, PertRake closely tracked the empirical gene mean and variance curve with r = 0.9999 and curve MAE = 0.0088, whereas PRnet, chemCPA, and STATE-ST distorted count variance with MAE = 0.140–0.206. Because cell-specific proportions and empirical library sizes both vary across cells, the Poisson sampling step forms a Poisson mixture that naturally produces droplet overdispersion without excess zero inflation ^26,27,34^. On a stratified *New line* subset, omitting Post-IPF reproduced the observed ~94% exact zeros, whereas empty column imputation in full PertRake introduced small values in (0, 1) that shrank with sample size (Extended Data Fig. 4a). Across sample sizes, PertRake held CP10K ≥ 1 detection near the observed 5.97% with the lowest gene variance MAE of all tested models (Extended Data Fig. 4b–c), and Post-IPF can be disabled when strict exact zeros are needed.

Finally, across 16 control VAEs matched for parameter count on independent non-Reactome and non-C3 metrics, PertRake VAE outperformed the unmasked Dense VAE on baseline centered SWD, NMF co-expression, and downstream cell cycle and dispersion metrics (Fig. 4d, Extended Data Fig. 5). However, Random VAE controls matched for mask degree performed comparably on every metric, showing that the sparse mask acts mainly as structured bottleneck regularization rather than specific pathway wiring.

### 2.5 Poisson raking preserves single-cell geometry and isolates the unseen-drug bottleneck

To characterize how the two raking stages interact and select the iteration schedule, we scanned a grid of iterations before and after sampling, denoted [*k*_pre_, *k*_post_], across all 5,762 validation *New line* conditions (Fig. 5a). The two stages proved strictly complementary. Without raking, both mean and distribution errors remained large; pre-raking alone stalled in mean error due to sampling variance, whereas post-raking alone stalled in single-cell SWD. The [4, 4] schedule lowered mean L1 error to *4.9* × *10*^—*7*^ and SWD to 0.119, matching deeper schedules, and was fixed for all test evaluations. On a frozen UMAP of the unseen test line H4, 5 µM Ixazomib citrate progressively shifted DMSO control cells across raking steps into the observed stress cluster (Fig. 5b; additional compounds and five-model comparisons appear in Extended Data Fig. 6).

**Fig. 5.**
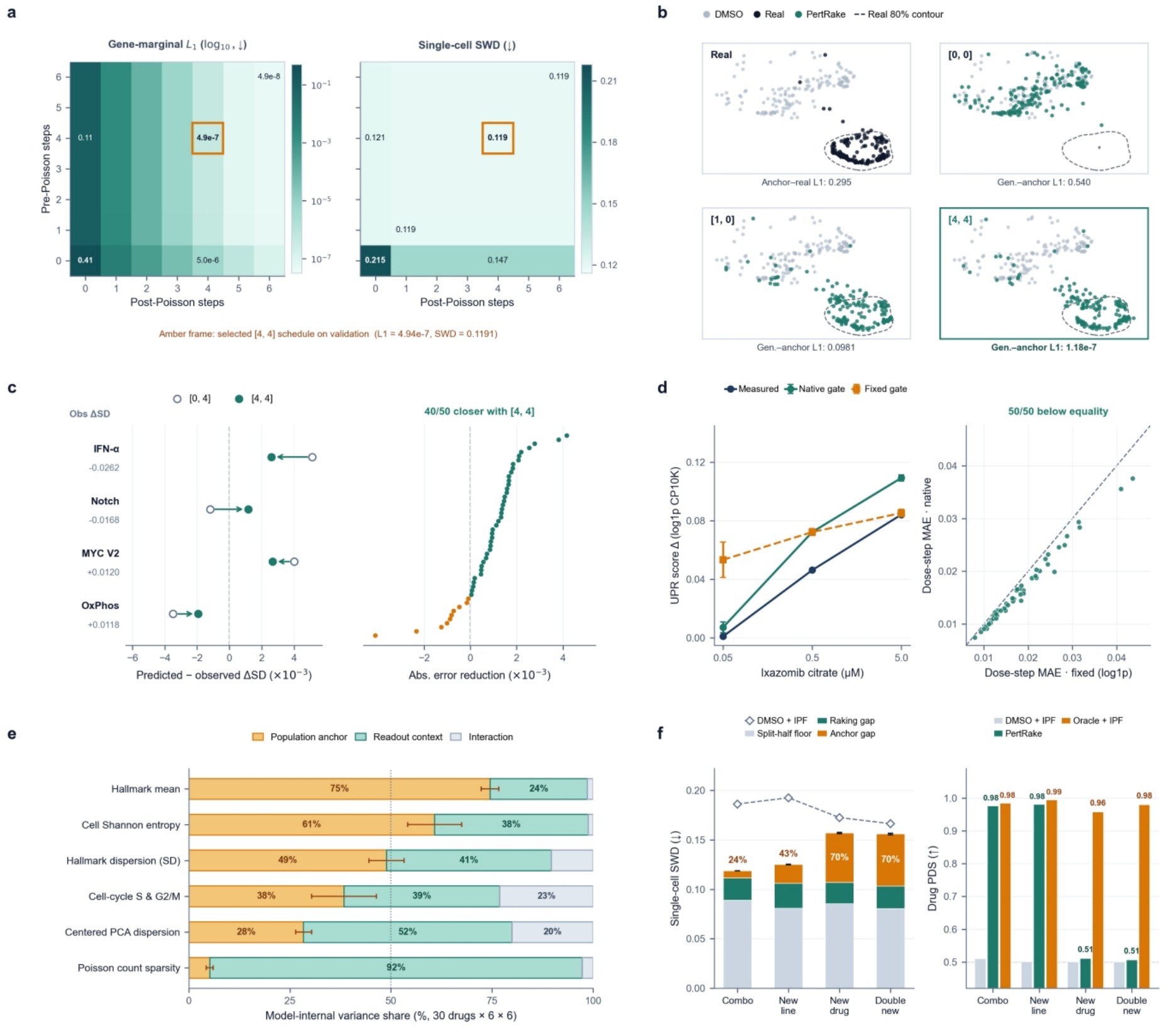
Raking convergence, mechanistic interventions, variance attribution, and split-half error decomposition. **a**, Seven-by-seven sweep of pre- and post-sampling raking iterations across all 5,762 validation *New line* conditions (six validation cell lines, three training seeds and three sampling draws), showing gene-marginal *L_1_* residuals on a log*_10_* color scale (left) and single-cell SWD (right). Amber frames highlight the selected [4, 4] schedule. **b**, Frozen real UMAP trajectories on unseen cell line H4 treated with 5 µM Ixazomib citrate, showing real cells and [0, 0], [1, 0], and [4, 4] predictions alongside observed 80% density contours and anchor *L_1_* distances. Additional compounds and five-model comparisons appear in Extended Data Fig. 6. **c**, Single-cell pathway dispersion shift (*Δ*SD) error comparing [4, 4] and [0, 4] across 50 MSigDB Hallmark pathways on 121 top-quintile conditions, showing four representative pathways with observed *Δ*SD values (left) and the error reduction distribution across all 50 pathways (right). **d**, Internal clamping of the main dose gate at 0.5 µM across all 13,630 conditions, showing Ixazomib citrate unfolded protein response shifts across six unseen cell lines with three-seed standard deviations (left) and adjacent dose step MAE across 50 Hallmark pathways over 3,912 triplets (right). **e**, Two-way variance attribution across 1,080 cross-line counterfactual swaps pairing 30 drugs across six anchor lines and six DMSO control lines. Error bars show standard deviations across anchor lines. **f**, Split-half error decomposition across 4,238 conditions separating total SWD into sampling noise floor, readout geometric gap, and anchor gap with anchor shares labeled (left), alongside Drug PDS comparing DMSO + IPF, PertRake, and Oracle + IPF on the same subset (right).

To test whether pre-raking improves single-cell heterogeneity under strong perturbations, we compared predictions with and without pre-raking before Poisson sampling under identical frozen PertRake VAE and anchor weights across 50 MSigDB Hallmark pathways ^35^ (Fig. 5c). On strong Q5 perturbations, pre-raking reduced single-cell dispersion shift *Δ*SD error on 40 of 50 pathways, bringing predictions closer to observed shifts across both contracting pathways such as IFN-α and Notch and expanding pathways such as MYC V2 and OxPhos. To test the dose gate directly, we clamped only the main dose gate at 0.5 µM while keeping all other branches unchanged (Fig. 5d). For Ixazomib citrate, the observed high-dose UPR shift was +0.038; the native model predicted +0.037, whereas clamping collapsed it to +0.013. Across all complete dose triplets, the native gate cut adjacent dose step MAE by 10.5%, improving every Hallmark pathway in every seed.

We next examined how output variance partitions between the population anchor and the input DMSO control cells. Pairing anchor predictions from one cell line with DMSO control cells from another in counterfactual swaps attributed 74.5% of Hallmark mean variance to the anchor, whereas the input DMSO control cells accounted for 51.6% of centered PCA dispersion and 92.2% of Poisson sparsity (Fig. 5e). A paired control on real data holding 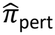, library draws, and raking fixed confirmed this separation: replacing *Q_0_* with homogeneous or gene-permuted profiles degraded every single-cell structure metric, showing that native DMSO control co-expression adds independent fidelity (Extended Data Fig. 7b, Supplementary Note 3).

Finally, we split real treated cells per condition into two disjoint halves to separate empirical sampling noise, the readout’s own geometric gap under observed means, and the anchor’s prediction error (Fig. 5f). While the readout geometric gap remained nearly constant across tasks at +0.022 to +0.025, the anchor share of excess SWD rose from 23.9% on *Combo* and 43.3% on *New line* to roughly 70% on *New drug* and *Double new* (Supplementary Note 3). Moreover, passing observed mean gene proportions directly into the same Poisson-IPF readout immediately raised unseen drug Drug PDS from ~0.51 to 0.958 on *New drug* and 0.979 on *Double new*. This demonstrates that Poisson-IPF preserves compound identity and locates the unseen drug bottleneck in the population anchor. To bound the geometric limit of raking on a fixed DMSO control support, we compared inference Raking KL with the fraction of treated cells outside the DMSO control manifold across stratified test conditions (Extended Data Fig. 7a). Both tracked closely at r = 0.664, with high-dose HDAC inhibitors such as Panobinostat and Belinostat marking extreme cases that push most cells off the DMSO control manifold.

### 2.6 Biological fidelity and external dataset validation

Beyond statistical accuracy, we first tested regulatory and pharmacological fidelity by inferring upstream transcription factor activities and retrieving drug mechanisms of action. Across 347 directed human CollecTRI transcription factor regulons ^36^, PertRake led all four tasks with sign-aware AUROC ranging from 0.756 on *Double new* to 0.925 on *Combo*, and tracked observed directional concordance across four classic mechanism and regulon cascades (Extended Data Fig. 8a–b). Next, to test whether predicted expression captures shared biology beyond chemical similarity, we excluded drug pairs sharing a Bemis–Murcko scaffold ^37^ and evaluated mechanism of action retrieval on *New line* (Fig. 6a). PertRake reached a Macro-AP of 0.140, matching observed expression and far above Protocol Baseline at 0.048; removing shared scaffolds reduced PertRake retrieval by only 4.3%, compared with a 22.2% drop for raw 2D ECFP4 similarity (Extended Data Fig. 8c).

**Fig. 6.**
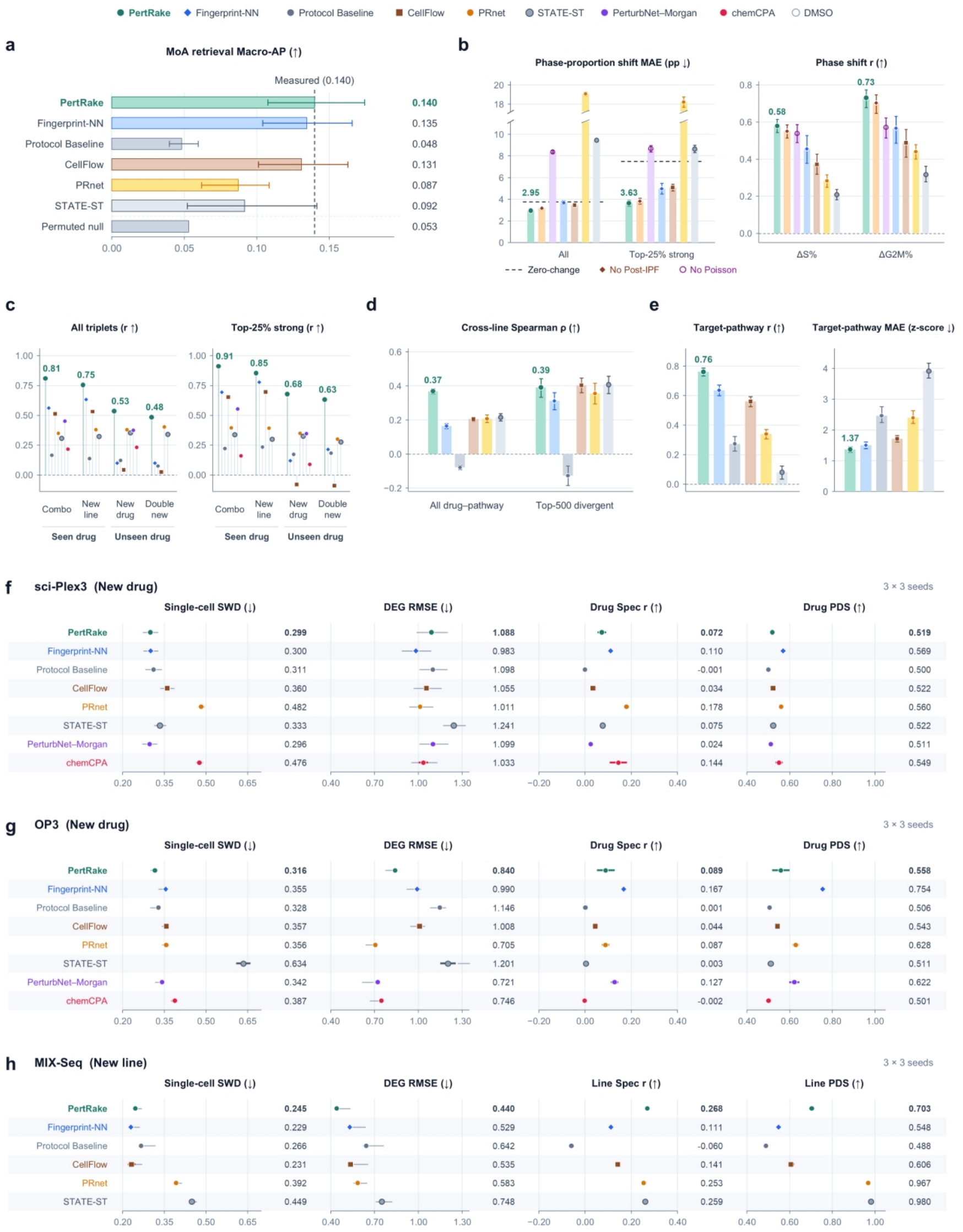
Biological fidelity and independent retraining across external datasets. **a**, Mechanism of action retrieval Macro-AP on *New line* after excluding drug pairs sharing a Bemis–Murcko scaffold (105 queries across 53 classes). The dashed line indicates the observed expression reference, and error bars show 95% query bootstrap confidence intervals. **b**, Single-cell Tirosh cell cycle proportion shift MAE (left) and correlations (right) across 5,762 *New line* conditions and the top 25% strongest perturbations, shown alongside No Post-IPF and No Poisson ablations. Dashed lines mark the zero-change baseline. **c**, Hallmark pathway dose slope correlations across all 3,912 three-dose triplets (left) and the top 25% strongest responses (right). **d**, Mean Spearman *ρ* for cross-line pathway sensitivity ranking across all 12,850 drug and pathway pairs and the top 500 most divergent pairs, with 95% bootstrap confidence intervals. **e**, Pathway Stouffer z-score correlation (left) and MAE (right) across 129 drug parents with known targets mapped to Reactome pathways in Open Targets, with error bars showing 95% drug bootstrap confidence intervals. **f–h**, Independent retraining benchmarks on 2,000 training highly variable genes for sci-Plex3 (**f**, *n* = *108*), OP3 (**g**, *n* = *379*), and MIX-Seq (**h**, *n* = *118*). Thick colored bars show standard deviations across three training seeds, and thin gray bars show 95% condition bootstrap confidence intervals for SWD and DEG RMSE.

We next evaluated cellular phenotypes and pathway trends on unseen cell lines across cell cycle shifts, three-dose pathway slopes, sensitivity ranking across cell lines, and known drug target pathways. Using Tirosh gene signatures ^38^ to infer single-cell S and G2/M shifts across *New line*, PertRake achieved the lowest error at 2.95 percentage points (pp) overall and 3.63 pp on strong perturbations, together with the highest correlations for both S and G2/M shifts; by contrast, omitting Poisson sampling inflated cell cycle error to 8.39 pp (Fig. 6b). Across Hallmark pathways, PertRake led three-dose slope correlations across all four tasks (Fig. 6c) and led sensitivity ranking across cell lines with Spearman *ρ* = *0.37*, matching CellFlow on the top 500 divergent pairs (Fig. 6d). Across Reactome pathways mapped to 129 drug parents with known targets in Open Targets ^39^, predicted and observed pathway activities correlated at r = 0.76 (Fig. 6e).

To test generalization across sequencing platforms and primary human cells, we retrained all applicable models independently on the top 2,000 training highly variable genes of three external datasets (Fig. 6f–h, Supplementary Note 2). On the two unseen drug benchmarks, PertRake remained in the top tier for single-cell SWD while mean errors varied across these smaller compound libraries. On sci-Plex3 cancer cell lines, PertRake achieved a near-best single-cell SWD of 0.299, close to PerturbNet–Morgan at 0.296 and Fingerprint-NN at 0.300, with mid-range DEG RMSE and weak unseen drug specificity across all models (Fig. 6f). On primary human peripheral blood mononuclear cells in OP3, PertRake achieved the lowest single-cell SWD of all tested models at 0.316. Its OP3 DEG RMSE of 0.840 beat CellFlow and STATE-ST but trailed PRnet, PerturbNet–Morgan, and chemCPA, reflecting the same unseen drug anchor bottleneck (Fig. 6g). By contrast, on MIX-Seq across 20 unseen cancer cell lines, PertRake led clearly in DEG RMSE at 0.440 and ranked first in cell line specificity at 0.268 with low SWD (Fig. 6h). Although STATE-ST and PRnet scored higher on Line PDS on MIX-Seq, both suffered substantially larger distributional and expression magnitude errors.

### 2.7 PertRake resolves mechanism-specific pathway and cell-cycle responses to targeted therapies

To examine biological specificity systematically across the benchmark, we first screened all 185 seen drugs covering all six test cell lines and three doses on *New line* (Fig. 7a). PertRake achieved positive residual correlation across cell lines on 184 of 185 drugs, with vincristine as the sole negative case. Whereas the very top divergence ranks are dominated by broad cytotoxic agents such as Idarubicin (#1), we selected three clinically targeted therapies from the top 30 most divergent compounds whose residual correlations fall within the mid-to-upper cohort distribution and whose mechanisms span three orthogonal biological axes. Specifically, the CDK4/6 inhibitor Palbociclib ^40^ (#18) tests RB–E2F transcriptional repression and G1 arrest, the proteasome inhibitor Ixazomib citrate ^41^ (#20) tests proteotoxic unfolded protein response (UPR) activation and G2/M enrichment, and the MEK inhibitor Trametinib (#29) tests canonical MAPK pathway suppression and G1 arrest.

**Fig. 7.**
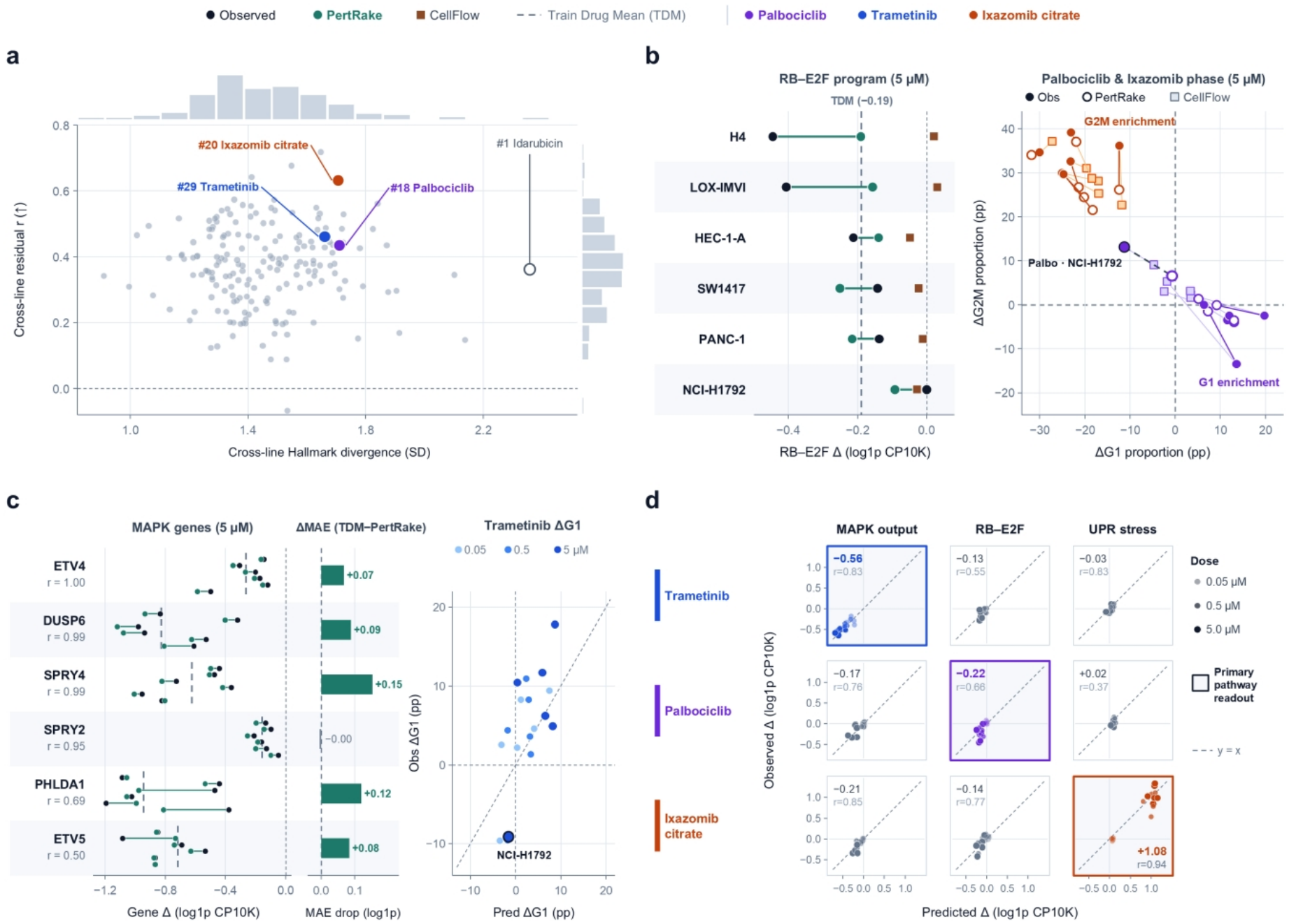
Cohort screening and targeted drug case studies across unseen cell lines. **a**, Cross-line Hallmark pathway divergence plotted against PertRake cross-line residual correlation across all 185 seen drugs covering six held-out cell lines and three doses on *New line*. Marginal histograms show score distributions, and highlighted points mark the three case-study compounds and the highest-divergence compound Idarubicin. **b**, RB–E2F repression under 5 µM Palbociclib across six unseen cell lines comparing observed data, PertRake, CellFlow, and the static training drug mean TDM (left), together with single-cell *Δ*G1% and *Δ*G2M% phase transitions for 5 µM Palbociclib and Ixazomib citrate marking outlier line NCI-H1792 (right). **c**, Single-gene MAPK output shifts under 5 µM Trametinib across six unseen cell lines (left), error reductions over TDM (middle), and single-cell G1 arrest across all 18 cell line and dose conditions colored by dose with NCI-H1792 circled (right). **d**, Three-by-three mechanism specificity matrix crossing the three drugs with MAPK, RB–E2F, and UPR pathways across all doses, with predicted values on the horizontal axis, observed values on the vertical axis, and dashed identity lines. Top labels report observed 5 µM mean shifts, bottom labels report Pearson correlations across 18 conditions, and colored frames mark each drug’s primary target pathway.

To test cell cycle arrest and proteasome stress responses across cell lines, we first compared Palbociclib RB–E2F repression and single-cell cycle phase shifts under Palbociclib and Ixazomib citrate (Fig. 7b). Under Palbociclib, PertRake captured RB–E2F repression across all cell line and dose conditions with r = 0.66, compared with 0.04 for CellFlow, and identified NCI-H1792 as the least repressed cell line at 5 µM; across the six cell lines at 5 µM alone, correlation was modest, though still ahead of inversely correlated CellFlow. On single-cell cycle phenotypes, PertRake separated Palbociclib G1 enrichment from Ixazomib citrate G2/M enrichment with errors of 3.8 and 4.6 pp, outperforming CellFlow on both drugs with NCI-H1792 as a single outlier line.

For the MEK inhibitor Trametinib, which blocks MAPK signaling, we tested single-gene suppression across six canonical MAPK transcriptional output genes ^42^ at 5 µM together with single-cell G1 arrest (Fig. 7c). PertRake recovered expression gradients across cell lines, reaching r ≥ 0.99 on ETV4, DUSP6, and SPRY4 and positive correlations across the remaining three genes; it reduced error relative to the static training drug mean on five of the six genes and captured G1 arrest across all conditions at 5.1 pp MAE, again with NCI-H1792 as an outlier. Finally, to verify that these predictions reflect mechanism specificity rather than generic cytotoxicity, we constructed a 3 × 3 response matrix across the three drugs and three pathways (Fig. 7d). High-dose shifts were strongest along the diagonal: Trametinib suppressed MAPK output at r = 0.83, Palbociclib suppressed RB–E2F at r = 0.66, and Ixazomib citrate activated UPR at r = 0.94, whereas off-diagonal shifts remained small, confirming mechanism-specific prediction across unseen cell lines.

## 3. Discussion

Predicting single-cell transcriptional responses to chemical perturbations does not require fitting population shifts and sparse single-cell distributions within a single neural network. By predicting treated gene proportions in population space and applying Poisson iterative proportional fitting with empirical library size sampling to matched control cells, PertRake improves expression accuracy, count calibration, and inference speed simultaneously. Even pairing linear ridge regression with the same Poisson-IPF readout surpasses all tested end-to-end deep baselines across all four tasks. These findings explain why single-network deep models often trail simple baselines on average expression changes ^22,23^, support subtask decomposition in perturbation modeling ^43^, and provide empirical evidence for measurement noise scaling theory ^24^ by showing that learning at the population level alleviates single-cell undersampling noise without losing single-cell resolution.

Our findings also clarify the complementary roles of calibrated Poisson raking and end-to-end generative models ^9,11,13,16–19,21,33^, including discrete count generators such as CFGen ^44^. Counterfactual swaps and paired control structure experiments directly confirm that retaining native control co-expression drives single-cell geometry and cell cycle fidelity under a fixed mean target, while combining heterogeneous baseline proportions with empirical library sizes restores droplet overdispersion ^26,27^. Calibrated raking is therefore well suited to routine chemical screening and transferring seen drugs to unseen cellular backgrounds, whereas end-to-end generative models remain essential when extreme interventions create de novo cell types or fundamentally rewire regulatory networks.

This design also has practical implications for perturbation atlas construction and virtual screening. Our data scaling results show that given a control cell pool for a new cell line, PertRake transfers reliably even from a small training panel while continuing to benefit from greater drug and cell line diversity, offering guidance for allocating limited experimental capacity. Relying only on standard 2D chemical fingerprints and matched control cells without external chemical foundation models also allows millisecond screening across large compound libraries. In addition, linking population prediction and single-cell reconstruction through an explicit target makes errors directly diagnosable, distinguishing failures in mean estimation from limits in single-cell geometry.

Two conceptual boundaries define where future work is most needed. First, 2D chemical fingerprints alone do not allow any tested model to distinguish compound-specific identities among unseen drugs, limiting ranking across novel scaffolds and explaining variable mean errors on smaller external libraries such as sci-Plex3 and OP3. Because substituting observed means places this bottleneck in the population anchor rather than Poisson-IPF, future work should focus on enriching the anchor with drug target priors, protein–ligand features, or 3D molecular representations. Second, raking control cells cannot fully capture extreme perturbations that push cells far outside the control manifold or interpolate unseen intermediate concentrations under discrete dose encodings; combining the explicit population target with lightweight residual corrections and continuous dose functions is a natural extension. Finally, while MIX-Seq and OP3 support transfer across platforms and primary immune cells, extending this approach to drug combinations, long differentiation trajectories, genetic perturbations ^45^, and primary solid tissues requires direct testing. Overall, calibrated Poisson raking provides a lightweight, biologically grounded mechanism for turning population-level estimates into realistic single-cell perturbation profiles, offering an accurate, fast, and diagnosable foundation for virtual drug screening and cellular modeling.

## 4. Methods

### 4.1 Datasets, gene selection, and data splitting

The primary benchmark was constructed from the Tahoe-100M single-cell chemical perturbation atlas ^7^. We retained experimental conditions containing at least 100 treated cells and 100 matched DMSO control cells from the same cell line and plate, and canonicalized salt forms and stereoisomers into unique drug parents. This filtering yielded 48 cancer cell lines and 353 drug parents profiled across three concentrations: 0.05, 0.5, and 5.0 µM (Table 1, Supplementary Note 1).

To evaluate generalization across both biological and chemical dimensions, we partitioned drug parents and cell lines into disjoint training, validation, and test splits. All salt forms and stereoisomers of each compound were assigned to the same split. Cell lines were stratified by organ of origin so that every held-out organ retained at least one training line. Within the training grid, unseen drug and line combinations (*Combo*) were held out in disjoint cell line blocks across all three doses.

All models shared a common axis of 14,000 Ensembl genes selected on the training split from genes detected across all cell lines. We selected 10,000 highly variable genes using median Seurat v3 variance across plates on training DMSO control cells. We then added 4,000 differentially expressed genes identified by two-sided Wilcoxon rank-sum testing across training conditions, split equally between shared and context specific responses. Every single-cell expression profile was normalized to counts per 10,000 (CP10K) on this fixed gene axis.

Model training, PertRake VAE fitting, feature standardization, and evaluation PCA projection were all confined to the training split. At inference, every method received identical matched DMSO control pools. For external validation, we processed sci-Plex3 ^5^, OP3 ^28^, and MIX-Seq ^29^ independently, selecting training highly variable genes, normalizing to CP10K, and fitting evaluation PCA on each dataset’s training split (Table 1).

### 4.2 Control pathway and residual VAE

PertRake VAE models baseline transcriptional variation solely from training DMSO control cells (Fig. 1a). Its role is to map sparse raw counts into a smooth, strictly positive baseline proportion matrix *Q_0_* > *0* that supports downstream multiplicative raking. To incorporate biological pathway structure into the decoder, we constructed a sparse binary mask *M* by greedily selecting 768 non-redundant modules with low pairwise overlap coefficient from human Reactome pathways ^31^ and MSigDB C3 transcription factor target sets ^32^.

The encoder uses a factorized multilayer perceptron with LayerNorm, SiLU activations, and dropout to compress log1p CP10K profiles into posterior mean and log-variance heads. The latent representation is partitioned into pathway latents *z*_path_ and residual latents *z*_res_. Exact layer widths and parameter breakdowns are reported in Table 2 and Supplementary Note 2.

The decoder sums the sparse masked pathway weights, a compact residual network 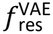, and a gene bias *b*_dec_, then applies softmax to produce baseline gene proportions *q_0_*(*z*_*i*_) ∈ *Δ*^*G*−*1*^ stacked into *Q_0_*:

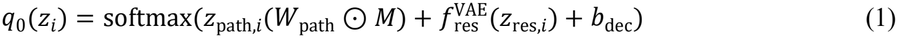

We trained PertRake VAE on raw DMSO control counts *X*_*i,g*_ with cell library sizes *L*_*i*_ = ∑*_g_ X*_*i,g*_, gene inverse dispersions *θ*_*g*_ > *0*, and batch pathway activity targets *T*. The objective combines negative binomial negative log-likelihood, split KL divergences, per-gene *L_2_* weight decay on residual decoder parameters *ψ*_res_, and active pathway correlation alignment ℒ_align_(*μ*_path_, *T*):

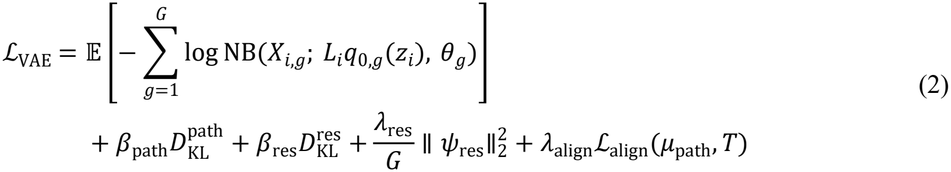

We trained the VAE for 50 epochs using AdamW with linear warmup and cosine learning rate decay. Numerical clipping bounds, regularization weights, and full optimization details are given in Supplementary Note 2. After validation selection, a single frozen PertRake VAE checkpoint remained fixed throughout anchor training and inference.

To test whether the sparse mask acts through specific pathway wiring or general bottleneck regularization, we conducted a controlled VAE ablation. We compared PertRake VAE against degree-preserving Maslov–Sneppen rewired Random VAE controls and parameter-matched unmasked Dense VAE controls. All variants shared identical encoders and optimization settings, differing only in the decoder bottleneck, except that the unmasked Dense VAE omitted the pathway alignment loss (λ_align_ = 0).

### 4.3 Basal-gated population anchor

The population anchor predicts treated gene proportions 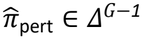 at the aggregated pool level, where technical sampling noise is greatly reduced (Fig. 1b). Its inputs combine three modalities. Chemical identity is encoded by log-transformed and normalized RDKit chiral 2D ECFP4 count fingerprints ^30^. Cellular context combines frozen PertRake VAE latent moments with training PCA means from matched DMSO control pools, paired with log concentration and discrete dose indicators.

Separate residual networks encode cell context *h*_cell_ and compound identity *h*_drug_. A residual interaction network fuses these representations into *h_cd_*, which is concatenated with a dose embedding *h_ρ_* to form *u* = [*h_cd_, h_ρ_*]. To capture both monotonic and biphasic dose responses across doses *k* ∈ {*1,2,3*}, a main dose gate combines softplus increments with a bounded biphasic correction:

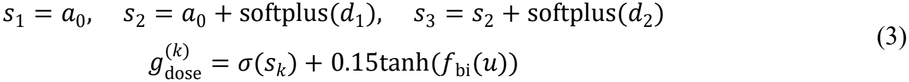

Pre-gated gene log shifts *Δ*_raw_ sum a dose bias with four low-rank factorized branches. These branches model cell background, dose-gated drug and context interactions via 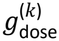, nonlinear residual shifts, and shared drug effects.

Given the matched DMSO control log baseline 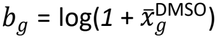, an asymmetric basal gate modulates *Δ*_raw_ using learnable global scalars *c*_±_ > *0* and *s_0_* ∈ (*0,1*). Setting *g*_−_(*0*) = *0* prevents unphysical negative shifts on silent genes, whereas *g*_+_(*0*) = *s_0_* > *0* permits silent genes to be induced:

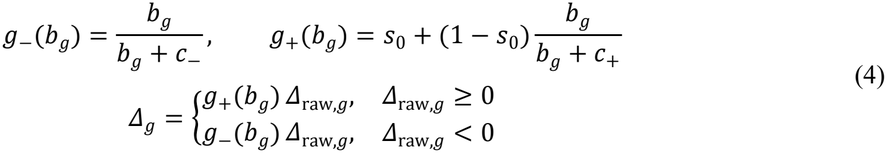

Clipped log expression *y*_*g*_ = max(*0, b*_*g*_ + *Δ*_*g*_) is inverted to linear scale and normalized onto the simplex as 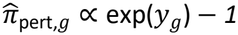.

The population anchor was trained for 45 epochs across three random seeds using AdamW with linear warmup, cosine learning rate decay, and exponential moving average weights. To provide in-batch drug and cell line contrast while curbing overfitting, each batch was formed by a grouped triplet sampler paired with drug and cell line mixup. The training objective balances three goals: expression reconstruction accuracy before and after simplex closure, adjacent dose step consistency, and compound and cell line discrimination through centered specificity, Drug PDS ranking, and an auxiliary latent shift head used only during training. Checkpoints were chosen by validation population performance; exact branch ranks, loss equations, weights, and overflow-safe closure are detailed in Supplementary Note 2.

### 4.4 Calibrated Poisson iterative proportional fitting

Calibrated Poisson-IPF converts population gene proportions into single-cell profiles without introducing learnable parameters (Fig. 1c). For any target condition, we sample *N* = *256* matched DMSO control cells from the same cell line and plate, then decode them with the frozen PertRake VAE to obtain the strictly positive baseline proportion matrix 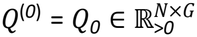. The readout then executes three fixed stages.

In the first stage, four iterations of iterative proportional fitting ^25^ alternate gene column scaling with cell row normalization to produce 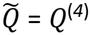:

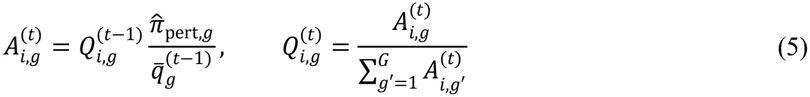

Here 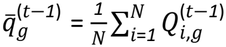 denotes the column mean. Denominator flooring, zero-row fallbacks, and first-pass empty column imputation are specified in Supplementary Note 2.

In the second stage, we draw sequencing depths *L*_*i*_ with replacement from the empirical DMSO library size distribution 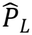 (DMSO). Discrete counts are then sampled from a Poisson distribution and normalized per cell to unit sum, retaining 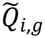 if a cell draws zero total count:

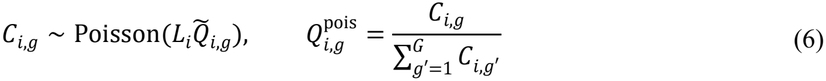

Because the Poisson rate 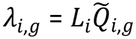 varies across cells, the law of total variance gives Var(*C*_*i,g*_) = 𝔼[*λ*_*i,g*_]+ Var(*λ*_*i,g*_) ≥ 𝔼[*C*_*i,g*_]. This Poisson mixture naturally reproduces droplet count overdispersion ^26^.

In the third stage, four additional iterations of equation (5) refine *Q*^pois^ with first-pass empty column imputation and scale the matrix to CP10K to output 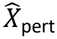. Converged deterministic IPF corresponds to minimum-KL Bregman projection, while the full procedure incorporates discrete sampling and empty column handling. At inference, we quantify how strongly a predicted target departs from the DMSO control support using the floored gene-marginal Kullback–Leibler divergence, denoted Raking KL, 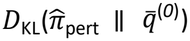.

### 4.5 Baselines and controlled ablations

All competing methods were trained and evaluated on the exact same splits and 14,000-gene axis (Table 2, Supplementary Note 2). Protocol Baseline adds the training mean log shift at the matching dose to the matched DMSO baseline, computed within the same line for seen lines and across training lines for unseen lines. Because the logarithm is concave, adding a uniform shift across unseen lines produces slightly negative centered line specificity. Fingerprint-NN transfers observed shifts from the nearest training drug parent ranked by Tanimoto similarity on FCFP4 fingerprints.

Five deep learning baselines were run from published upstream implementations across multiple training seeds and evaluation draws: CellFlow ^19^, PerturbNet–Morgan ^17^, PRnet ^16^, chemCPA ^13^, and STATE-ST ^21^. Because PerturbNet–Morgan and chemCPA rely on discrete training line indices, both were evaluated on seen cell lines only.

Controlled anchor ablations were designed to separate the effect of two-stage decoupling from auxiliary training choices. Separate variants removed all auxiliary losses, matched competitor binary fingerprints, or zeroed PertRake VAE features entering the anchor. Additional controls replaced *Q_0_* with raw DMSO proportions during raking or substituted linear ridge regression for the neural anchor. We also ran a larger sample variance control with matched post-raking on a stratified three-dose subset.

For the foundation model reference comparison, we ran public google/cellgemma-e4b ^33^ across all test conditions and compared pseudobulk predictions on shared genes under both native and CP10K scaling. Full details of the ablation variants, independent retraining on the three external datasets, and nested data scaling sweeps are given in Supplementary Note 2.

### 4.6 Evaluation metrics and composite scoring

All models were evaluated using *N* = *256* CP10K cells per condition. Let 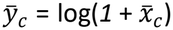 denote the log mean profile and 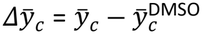 the perturbation shift. For each condition, the differentially expressed gene set *D*_*c*_ was defined from all observed treated cells and matched DMSO control cells by retaining genes detected in at least 10 combined cells that passed two-sided Wilcoxon testing (Benjamini–Hochberg FDR < 0.05), and taking up to 50 genes ranked by absolute log fold change.

Four metrics measure expression accuracy and dose response. Population MAE computes genome-wide error on 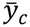, whereas DEG RMSE and Sign Acc measure shift magnitude error and directional concordance over *D*_*c*_. ΔDose RMSE averages genome-wide shift error across adjacent dose intervals.

Three specificity metrics evaluate compound and cell line identity. Drug Spec r and Drug PDS measure centered Pearson correlation and normalized *L_1_* match ranking across drug parents within matched cell line, dose, and plate contexts. Line Spec r measures centered correlation across cell lines within matched drug and dose contexts. Single-cell distributional geometry is assessed by 64D PCA SWD, which projects predicted and observed cells into training PCA space and averages empirical Wasserstein distances across random unit directions (Supplementary Note 3).

Metrics were averaged equally across experimental hierarchy levels and evaluation draws. Each metric was mapped to a normalized score *S*_*m*_ and combined as the weighted sum 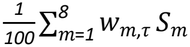 for each task *τ* (Table 3). For all four error metrics, the reference constant *B* equals Protocol Baseline’s test error on the same task, giving Protocol Baseline a constant score of 50.0. The overall score is the unweighted mean across the four tasks.

### 4.7 Perturbation stratification and genome-wide correlation

Chemical perturbations span a wide dynamic range from subtle baseline fluctuations to strong transcriptional remodeling. We therefore stratified test conditions into effect tertiles and quintiles based on observed perturbation magnitudes. Each condition’s reference magnitude was estimated by split-half cross-validation: all observed cells for that condition were randomly partitioned into two disjoint halves, and the inner product of their log-mean shifts was taken to remove finite-sample variance inflation in conditions with fewer cells. Within each stratum, we compared relative DEG RMSE and SWD reductions over Protocol Baseline as well as the paired difference between full PertRake and raw DMSO raking.

Expression fidelity beyond top differentially expressed genes was assessed across all 14,000 modeled genes. For every condition, we calculated the genome-wide Pearson correlation *r*_*Δ*_ between predicted and observed log shifts. Because average responses can partly reflect generic drug or stress trends shared across conditions, we also subtracted the training average shift for the matching cell line and dose from both predictions and observations, then computed the resulting residual correlation.

### 4.8 Single-cell count calibration

Accurate mean predictions can still fail as synthetic single-cell profiles if they distort technical variance or gene sparsity. We assessed count calibration across *New drug* conditions by comparing predicted and observed gene mean and variance curves on the log1p CP10K scale. Genes were grouped into expression bins by observed mean, and curve fidelity was summarized by Pearson correlation and mean absolute variance error across bins.

Exact zero rates depend strongly on both library depth and empty column handling after Poisson sampling. We therefore evaluated unbinned gene variance error and three-bin CP10K occupancy (exact zero, between zero and one, and at least one) on a stratified *New line* cohort. Repeating this evaluation across sample sizes (*N*∈ {*64,256,1024*}) tested whether sub-unity imputed entries shrink monotonically as cell count grows while preserving the effective detection rate at CP10K ≥ 1.

### 4.9 Raking convergence and pathway heterogeneity

PertRake applies four raking iterations before Poisson sampling and four iterations afterward. To examine how these two stages interact and select the schedule on validation data, we swept all iteration combinations across a seven-by-seven grid over all 5,762 validation *New line* conditions spanning the six validation cell lines. For each pair [*k*_pre_, *k*_post_], we tracked both the gene-marginal *L_1_* residual relative to 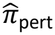 and single-cell SWD against observed cells, confirming convergence at [4, 4]. We also projected generated clouds from sequential raking stages onto a frozen observed UMAP of unseen test cell line H4 to visualize cell state migration directly.

Pre-raking adjusts cell proportions before discrete count sampling and can therefore shape cell-to-cell transcriptional heterogeneity under strong perturbations. Using identical frozen PertRake VAE and anchor weights, we compared predicted single-cell dispersion shifts *Δ*SD with and without pre-raking across the 50 MSigDB Hallmark pathways ^35^ on top-quintile *New line* conditions. For each pathway, *Δ*SD measures the change in cell-to-cell pathway score standard deviation relative to matched DMSO controls, allowing us to check whether pre-raking improves both dispersion contraction and expansion.

### 4.10 Dose gate intervention

The population anchor separates dose scaling from compound identity through the main dose gate in equation (3). We performed an internal intervention to test whether this gate drives nonlinear dose scaling across concentrations. Across all complete three-dose triplets in the test set, we clamped only the main dose gate output to its intermediate 0.5 µM state while leaving the dose bias, interaction branches, and basal gate untouched.

We then compared native and clamped predictions on two readouts. First, we tracked dose response trajectories of unfolded protein response (UPR) scores under Ixazomib citrate across unseen cell lines. Second, we computed adjacent dose step MAE across all 50 Hallmark pathways to verify whether clamping degraded dose transitions consistently across pathways and training seeds.

### 4.11 Variance attribution and control structure tests

Decoupled prediction combines two distinct sources of information: the predicted population target from the anchor and the cellular geometry encoded in the matched DMSO control pool. We partitioned output variance between these two sources using cross-line counterfactual swaps. Specifically, we paired anchor predictions from each test cell line with DMSO control cells drawn from every other test line across strong high-dose compounds, then applied two-way variance decomposition to pathway means, cellular entropy, pathway dispersion, cell cycle scores, centered PCA dispersion, and count sparsity.

To test whether native DMSO co-expression contributes independent single-cell fidelity on real data, we ran paired control structure experiments on the stratified *New line* cohort. Holding the predicted target 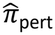, empirical library draws, and raking schedule identical, we replaced PertRake support *Q_0_* with either a homogeneous mean profile across cells or a gene-permuted version of *Q_0_*. All arms were evaluated against held-out split-half observed cells across SWD, centered SWD, Hallmark dispersion error, and cell cycle error.

### 4.12 Split-half error decomposition and support boundary

Because PertRake couples its two stages through an explicit population target, single-cell prediction error can be traced cleanly to either the anchor or the readout. For each evaluated condition, we randomly partitioned real treated cells into two disjoint halves. One half served as the held-out ground truth. The second half gave three progressive references: its direct distance to the first half defined the empirical sampling noise floor; passing its observed mean gene proportions through the unchanged Poisson-IPF readout isolated the readout geometric gap; and substituting the predicted anchor mean yielded the remaining anchor error. The same substitution also tested whether unseen drug ranking failure originates in the anchor or in raking.

Fixed-support raking reweights existing control states without synthesizing new cell lineages. We examined this geometric boundary across the stratified *New line* cohort by measuring the fraction of real treated cells whose nearest-neighbor distance in training PCA space exceeded the 99th percentile within the matched DMSO control pool. Correlating this novel-state fraction with inference Raking KL tested whether Raking KL flags extreme manifold shifts such as high-dose HDAC inhibition without accessing treated cells.

### 4.13 Transcription factor activity and mechanism retrieval

We inferred upstream transcription factor activities from predicted and observed expression shifts using ordinary least-squares univariate linear modeling over 347 directed human CollecTRI regulons ^36^. Activity recovery was quantified by sign-aware AUROC on the strongest transcription factor shifts across all four tasks, supplemented by directional concordance across four representative mechanism and regulon cascades.

We also tested whether predicted transcriptional profiles group compounds by shared mechanism of action rather than chemical structure alone. On *New line*, we ranked candidate drugs by transcriptional similarity to each query drug and computed mean average precision (Macro-AP) across mechanism classes. To remove trivial chemical analogs, compound pairs sharing a Bemis–Murcko chemical scaffold ^37^ were excluded from scoring, and retrieval sensitivity across scaffold and class-size filters was compared against observed expression and raw 2D ECFP4 similarity.

### 4.14 Cell cycle phenotypes and pathway sensitivity

Using Tirosh S and G2/M phase gene signatures ^38^, we classified individual predicted and observed cells across *New line* conditions and measured mean absolute error and Pearson correlation for drug-induced shifts in S and G2/M cell proportions. Comparing full PertRake with No Poisson and No Post-IPF ablations isolated the role of discrete count sampling in cycle scoring.

At the pathway level, we computed three-dose response slopes across the 50 Hallmark gene sets for every complete dose triplet across all four tasks. For each drug and pathway pair on *New line*, we also calculated Spearman rank correlations across the six unseen cell lines to assess sensitivity ranking accuracy, both overall and on the most divergent drug and pathway pairs. Finally, we mapped compounds with curated targets in Open Targets ^39^ to Reactome pathways and compared predicted against observed pathway Stouffer z-scores.

### 4.15 Cohort screening and targeted drug case studies

To survey biological specificity systematically across compounds, we first screened every seen drug that covered all six test cell lines and all three doses on *New line*. Each compound was characterized by its cross-line Hallmark pathway divergence and by PertRake’s cross-line residual correlation, providing an unbiased view of performance across the full cohort.

From the highest-divergence compounds, we selected three targeted agents with distinct biological mechanisms for focused analysis: the CDK4/6 inhibitor Palbociclib, the proteasome inhibitor Ixazomib citrate, and the MEK inhibitor Trametinib. We compared predicted and observed RB–E2F repression, single-cell G1 and G2/M phase transitions, single-gene suppression across six canonical MAPK transcriptional output genes ^42^, and a three-by-three mechanism specificity matrix crossing the three drugs with MAPK, RB–E2F, and UPR channels.

### 4.16 Inference runtime benchmarking

Inference latency was measured synchronously on a single idle NVIDIA A800 GPU at batch size one after warmup runs. Each timed call generated a complete single-cell condition profile of 256 cells over all 14,000 genes, and median runtimes were recorded across repeated invocations (Table 2).

For PertRake, we measured both cached execution reusing precomputed baseline support *Q_0_* and cold-start execution directly from raw DMSO control pools including the PertRake VAE encoder. All competing deep learning baselines were benchmarked under identical hardware and batch-size settings to provide directly comparable timings.

## Statistics and reproducibility

All learned models on Tahoe-100M were trained across three random seeds (42, 43, and 44) and evaluated across three independent 256-cell draws per condition (evaluation seeds 71042, 71043, and 71044). Primary 95% confidence intervals were estimated from 2,000 paired cluster bootstrap resamples, recomputing Protocol Baseline reference errors *B* inside each resample. Resampling jointly drew cell line and drug parent clusters on *Combo, New line*, and *Double new*, whereas on *New drug* it resampled the 44 unseen drug parent clusters with the 36 seen cell lines held fixed. Sample standard deviations across training seeds are reported alongside bootstrap intervals throughout. Ranking stability was checked by perturbing individual composite weights and by evaluating a held-out four-metric composite excluding all dose and specificity terms. External dataset benchmarks report three-seed standard deviations and 2,000-resample condition bootstrap confidence intervals.

All analyses were performed in Python using PyTorch, NumPy, SciPy, scikit-learn, RDKit, AnnData, and Scanpy; exact package versions, random seeds, and stratified evaluation cohort manifests are documented in Supplementary Notes 1–4.

## Data availability

No new sequencing data were generated in this study. All analyses reuse public datasets including Tahoe-100M ^7^, sci-Plex3 ^5^, OP3 ^28^, and MIX-Seq ^29^, together with public knowledgebases Reactome ^31^, MSigDB C3 ^32^, MSigDB Hallmark ^35^, CollecTRI ^36^, and Open Targets ^39^. Source Data, split manifests, and the 14,000-gene axis are provided with the manuscript and repository.

## Code availability

Training, inference, Poisson-IPF readout, evaluation, bootstrap, and plotting code for PertRake is available under the MIT License at https://github.com/DeeJ6126/PertRake.git. The repository also records the upstream commit hashes of all compared baselines, with CellFlow run in its separate JAX environment.

## Acknowledgements

This work was supported by the National Natural Science Foundation of China awards 32570787 (to M.C.), 32270709 (to M.C.), and 32300532 (to C.F.); National Key Research and Development Program of China award 2023YFE0112300 (to M.C.); Key R&D Program of Ningbo award 2025Z176 (to M.C.); and Science and Technology Innovation Leader of Zhejiang Province award 2022R52035 (to M.C.).

## Contributions

X.J., Y.S., and G.C. conceived the study. X.J. formulated the PertRake framework, developed the software package, performed all benchmark experiments and analyses, and wrote the draft. Y.S., C.F., and M.C. revised the manuscript, and C.F. and M.C. supervised the study. All authors approved the final manuscript.

## Extended Data Figures

**Extended Data Fig. 1.**
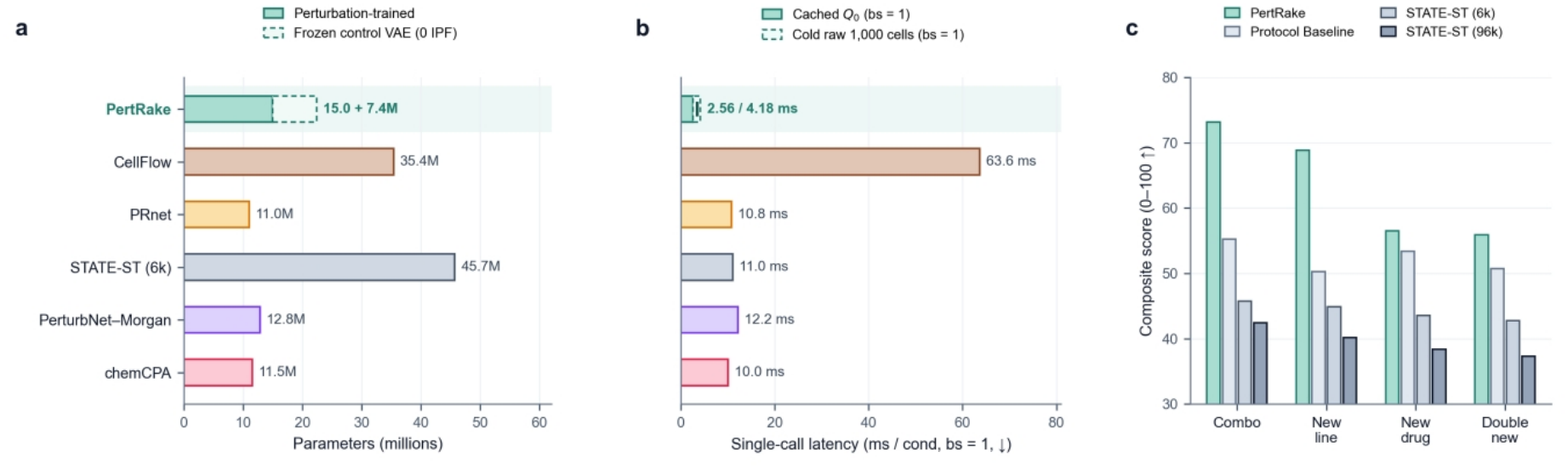
Model size, A800 inference latency, and extended STATE-ST training. **a**, Parameter breakdown in millions across all learned models, separating PertRake’s population anchor, frozen PertRake VAE, and parameterless readout. **b**, Synchronous median inference latency on a single idle NVIDIA A800 GPU at batch size one generating 256 cells across 14,000 genes. Timings compare PertRake using cached *Q_0_* or cold starts from 256 and 1,000 raw DMSO control cells against all deep baselines. **c**, Test composite scores for STATE-ST trained for 6k steps (mean across three seeds) and extended to 96k steps (seed 42), compared with Protocol Baseline and PertRake.

**Extended Data Fig. 2.**
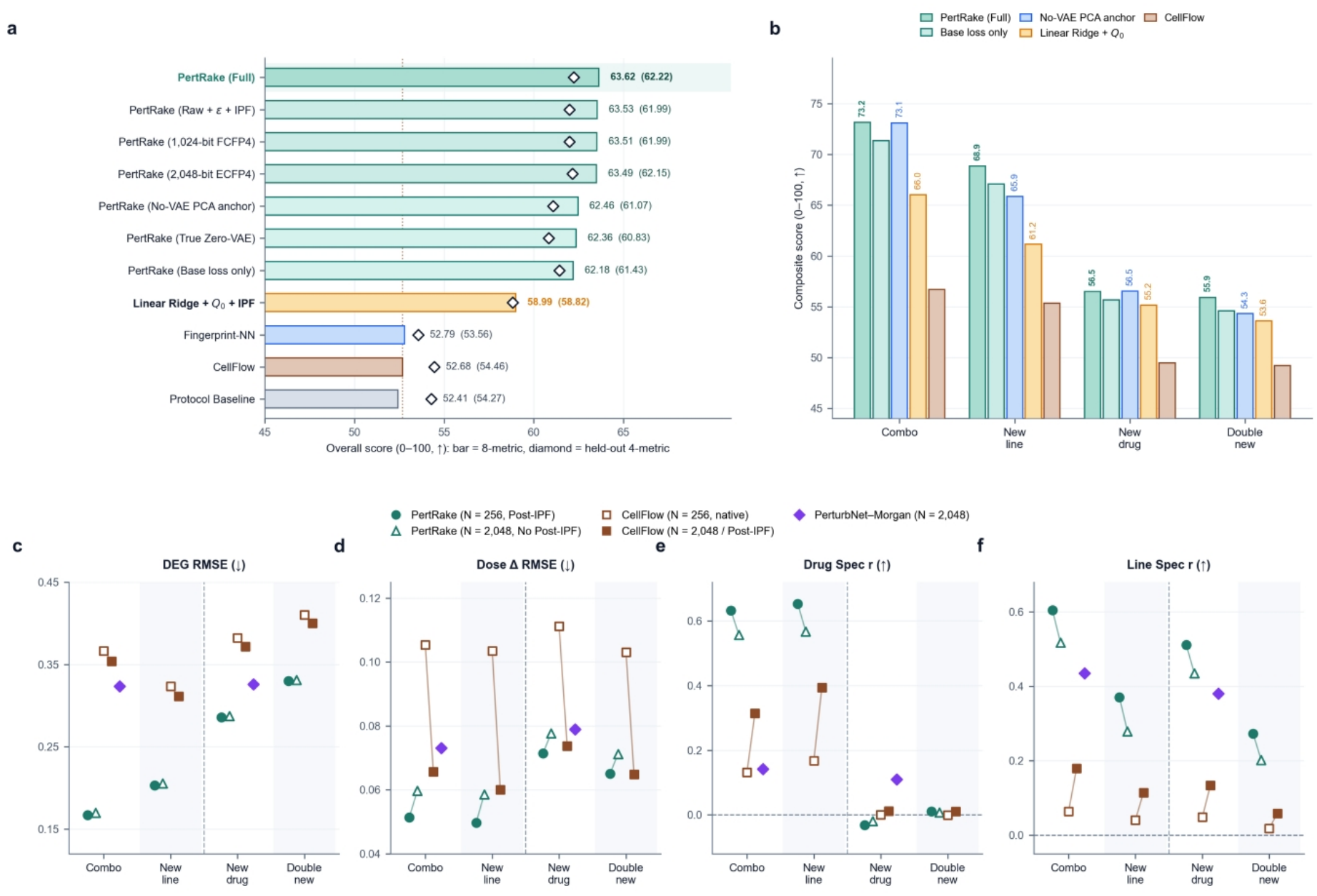
Controlled anchor ablations and variance reduction controls. **a**, Composite scores across eight metrics (bars) and a held-out composite across four metrics excluding all dose and specificity terms (diamonds) over all 13,630 test conditions, averaging three training seeds for each neural variant. **b**, Composite score breakdown by task across representative controlled ablations, illustrating the unseen cell line contribution of PertRake VAE features and the lead of linear ridge regression over CellFlow. **c–f**, Variance reduction controls across 1,271 stratified conditions comparing PertRake (*N* = *256* with Post-IPF and *N* = *2,048* without Post-IPF), CellFlow (*N* = *256, N* = *2,048*, and matched Post-IPF), and PerturbNet–Morgan (*N* = *2,048*) on DEG RMSE (**c**), *Δ*Dose RMSE (**d**), Drug Spec r (**e**), and Line Spec r (**f**).

**Extended Data Fig. 3.**
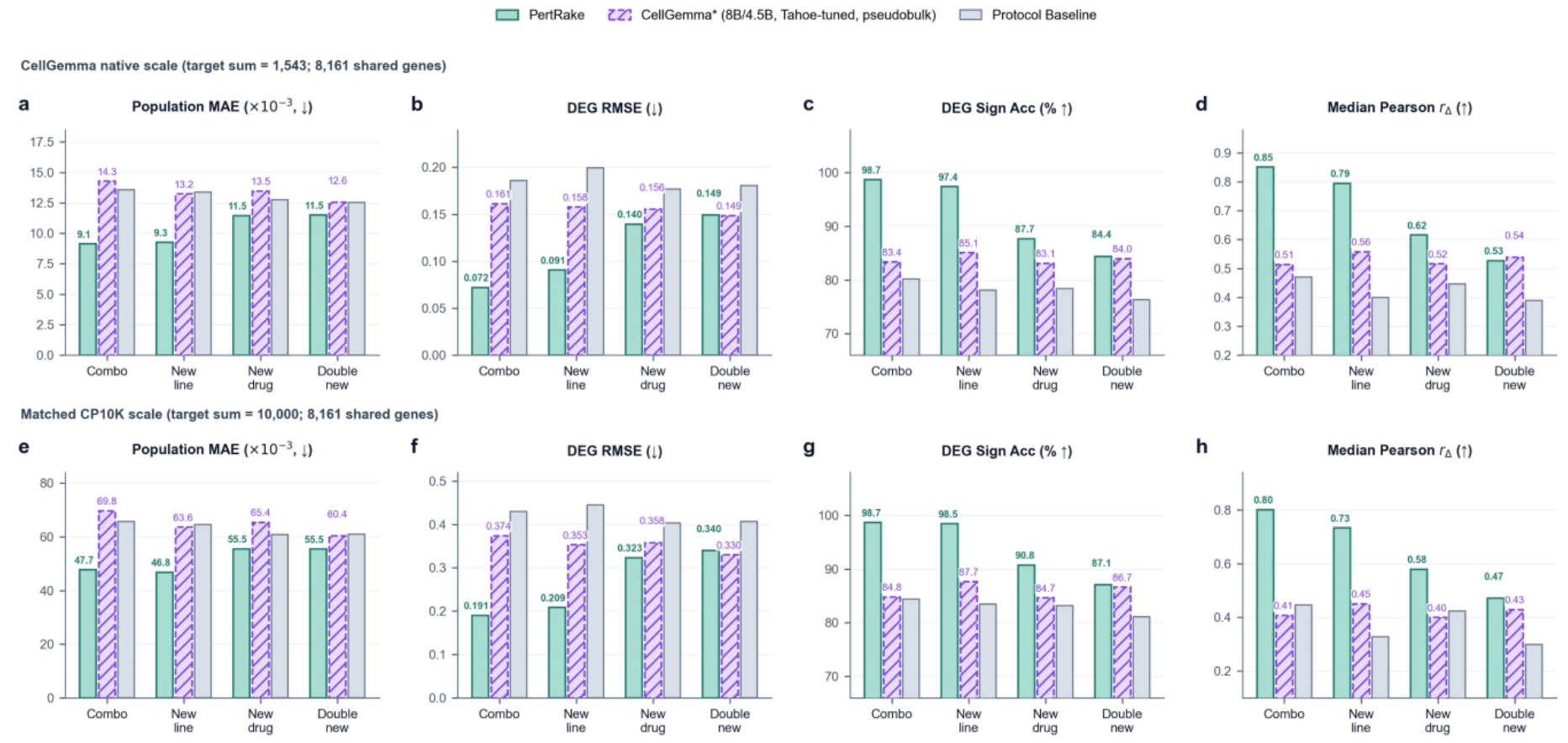
Pseudobulk comparison with the public foundation model google/cellgemma-e4b. Evaluation across all 13,630 test conditions over the 8,161 genes shared between CellGemma and the benchmark gene axis, comparing PertRake (mean across three seeds), CellGemma* (fine-tuned on Tahoe-100M), and Protocol Baseline. Panels compare native CellGemma scaling (**a–d**, top) and matched CP10K scaling (**e–h**, bottom) across Population MAE, DEG RMSE, DEG Sign Acc, and median genome-wide shift correlation *r*_*Δ*_.

**Extended Data Fig. 4.**
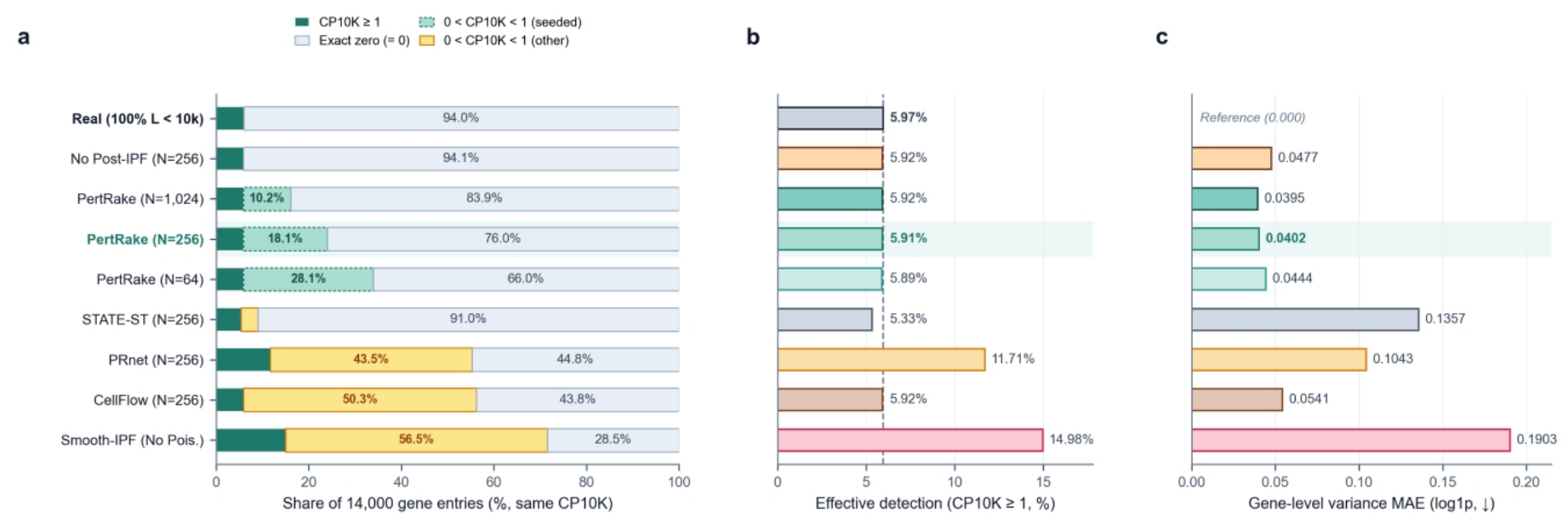
CP10K count occupancy, sample size scaling, and gene variance calibration. CP10K count distributions across 381 stratified *New line* conditions comparing real cells, PertRake without Post-IPF, full PertRake across sample sizes (*N*∈ {*64,256,1024*}), STATE-ST, PRnet, CellFlow, and Smooth-IPF. **a**, Stacked proportions of entries with CP10K ≥ 1, values in (0, 1), and exact zeros, showing monotonic shrinkage of PertRake’s intermediate bin as sample size grows. **b**, Effective detection rate at CP10K ≥ 1, with the dashed line marking the observed rate. **c**, Unbinned log1p CP10K variance MAE across all 14,000 genes.

**Extended Data Fig. 5.**
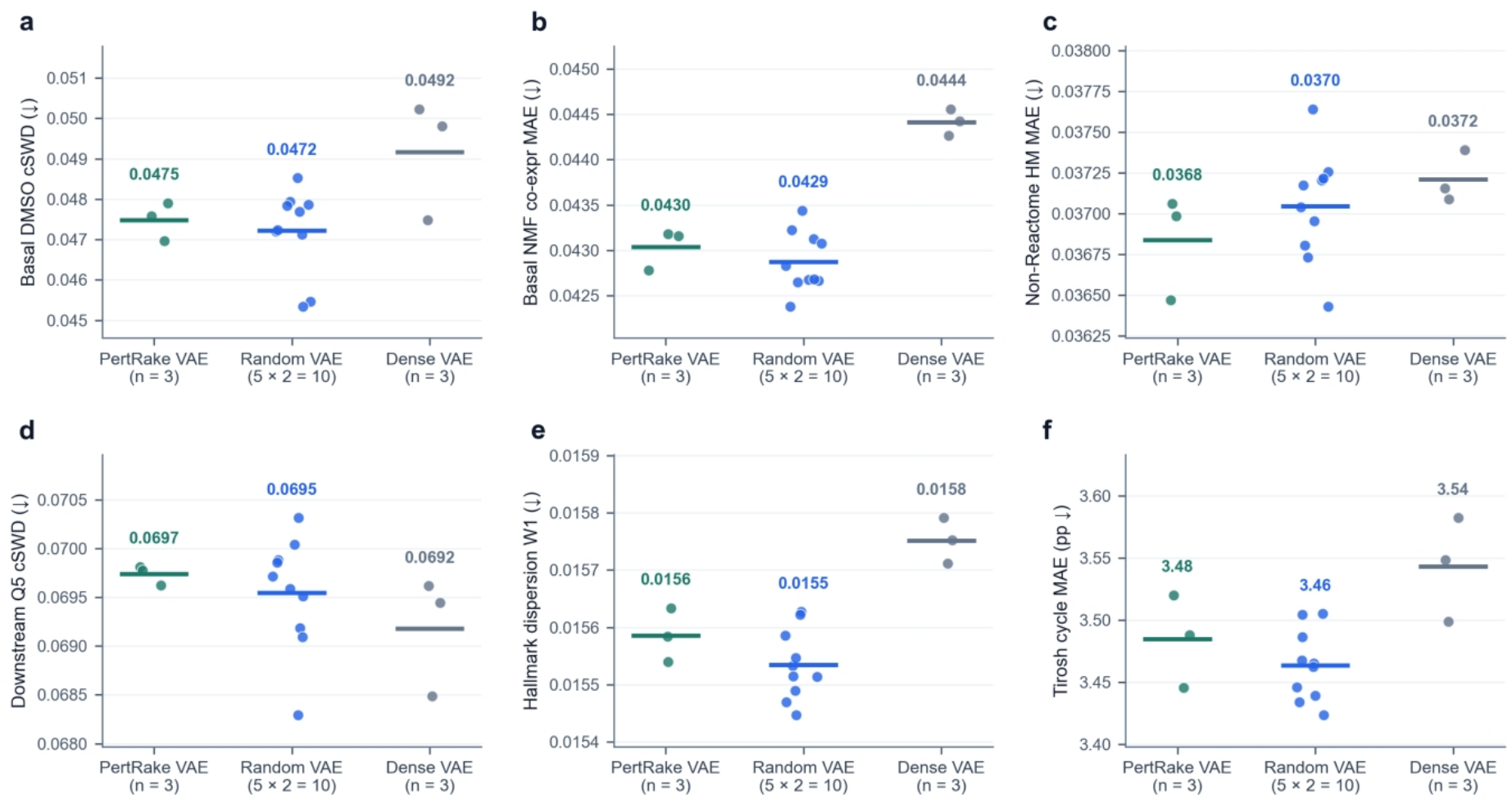
Ablation of 16 control VAEs on independent metrics. Comparison of all 16 control VAEs matched for parameter count, comprising PertRake VAE (*n* = *3*), degree-matched Random VAE (five rewired masks across two seeds), and unmasked Dense VAE (*n* = *3*). Panels show baseline DMSO centered 64D SWD (**a**), baseline NMF co-expression MAE (**b**), baseline non-Reactome Hallmark co-expression MAE (**c**), downstream Q5 centered cSWD (**d**), downstream Hallmark dispersion W1 (**e**), and non-Reactome Tirosh cell cycle MAE (**f**). Points represent individual checkpoints and horizontal bars mark group means.

**Extended Data Fig. 6.**
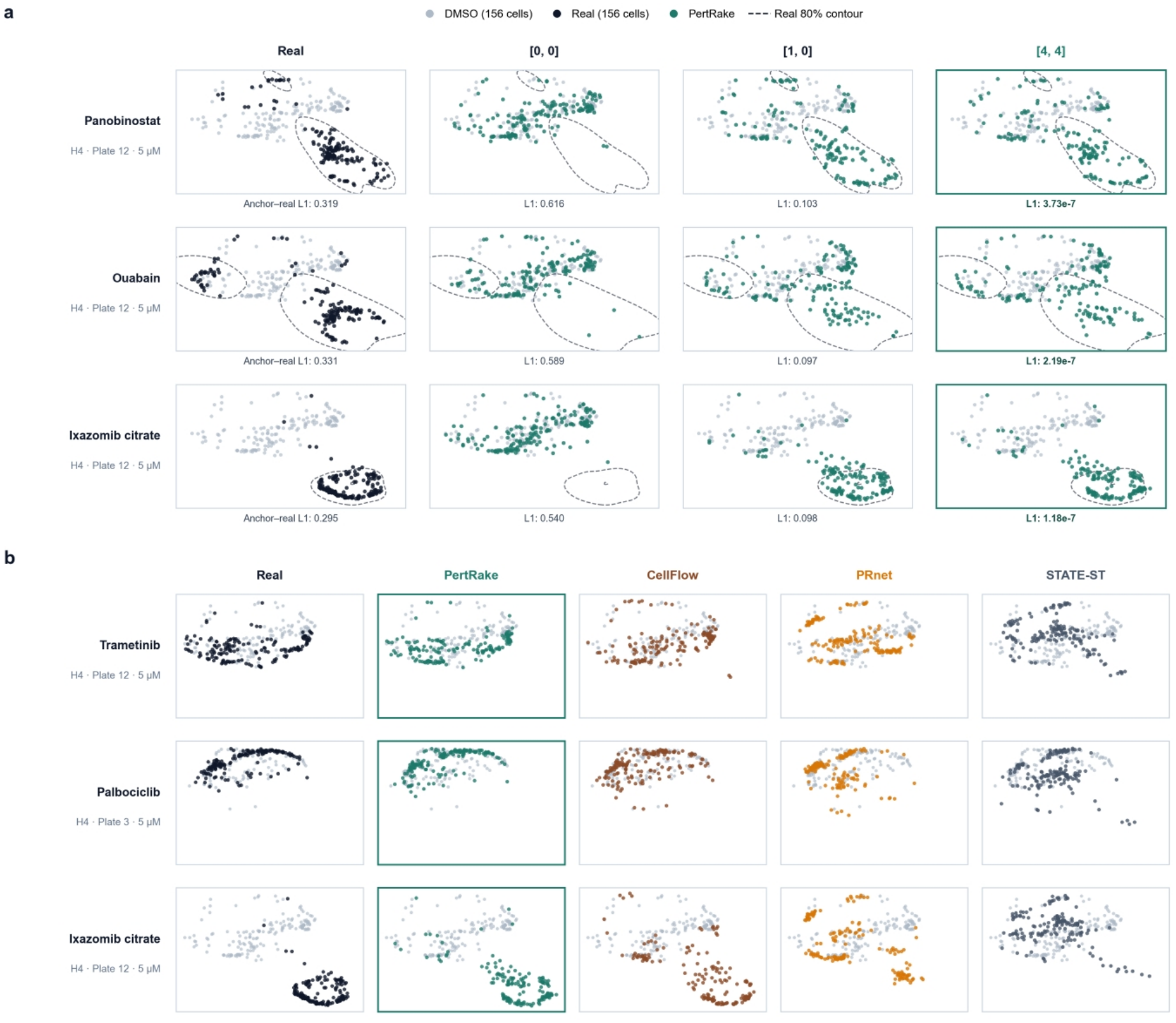
Frozen UMAP raking trajectories and model comparisons on unseen cell line H4. **a**, Raking trajectories from [0, 0] to [1, 0] and [4, 4] for the three strongest 5 µM perturbations on plate 12 (Panobinostat, Ouabain (Octahydrate), and Ixazomib citrate, 156 matched cells each, seed 42), showing observed 80% density contours and anchor *L_1_* distances below each panel. **b**, Single-cell predictions from Real data, PertRake, CellFlow, PRnet, and STATE-ST projected onto the frozen H4 UMAP for 5 µM Trametinib, Palbociclib, and Ixazomib citrate.

**Extended Data Fig. 7.**
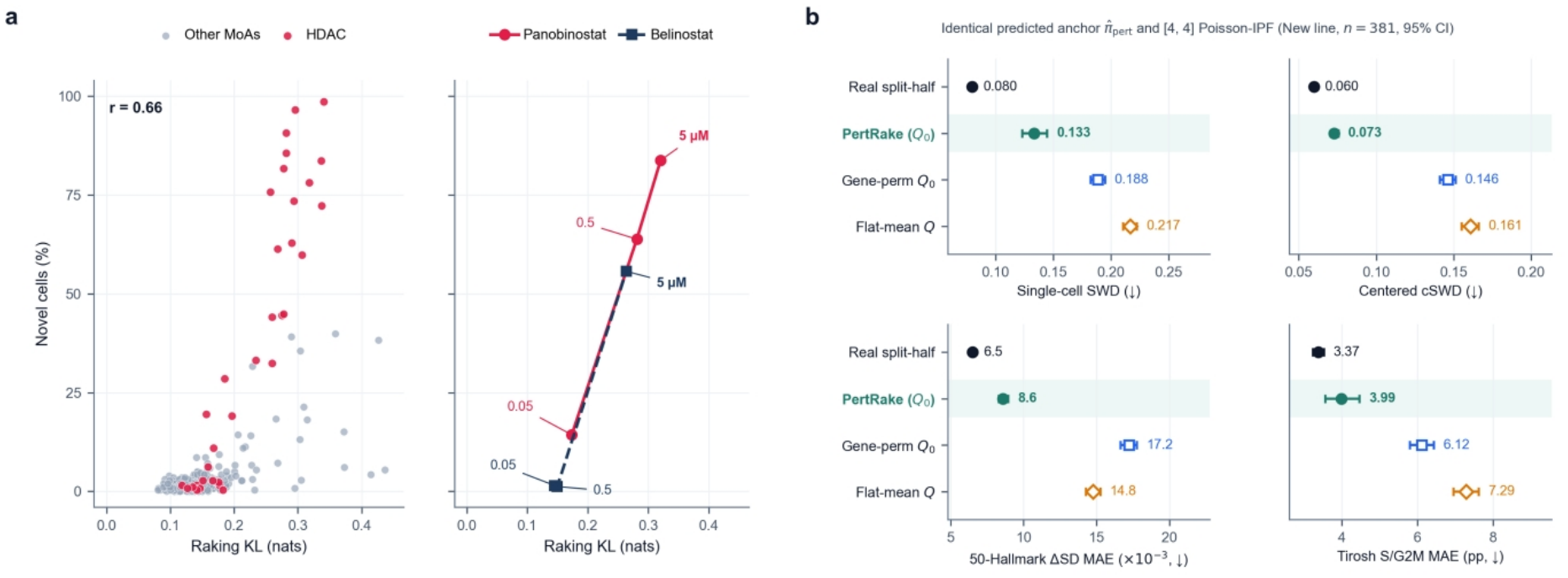
Raking KL support boundary and paired DMSO control experiments. **a**, Relationship between inference Raking KL and the fraction of real treated cells falling outside the 99th percentile DMSO nearest neighbor radius in 64D PCA space across 381 stratified *New line* conditions and 345 non-HDAC conditions (left), alongside dose trajectories for the HDAC inhibitors Panobinostat and Belinostat (right). **b**, Paired DMSO control experiments across the same 381 conditions (seed 42 across three draws evaluated against split-half real cells), comparing Real split-half, PertRake (*Q_0_*), gene permuted *Q_0_*, and homogeneous mean *Q* across SWD, centered cSWD, Hallmark *Δ*SD MAE, and Tirosh S and G2/M MAE. Error bars show 95% confidence intervals clustered across 106 drug parents.

**Extended Data Fig. 8.**
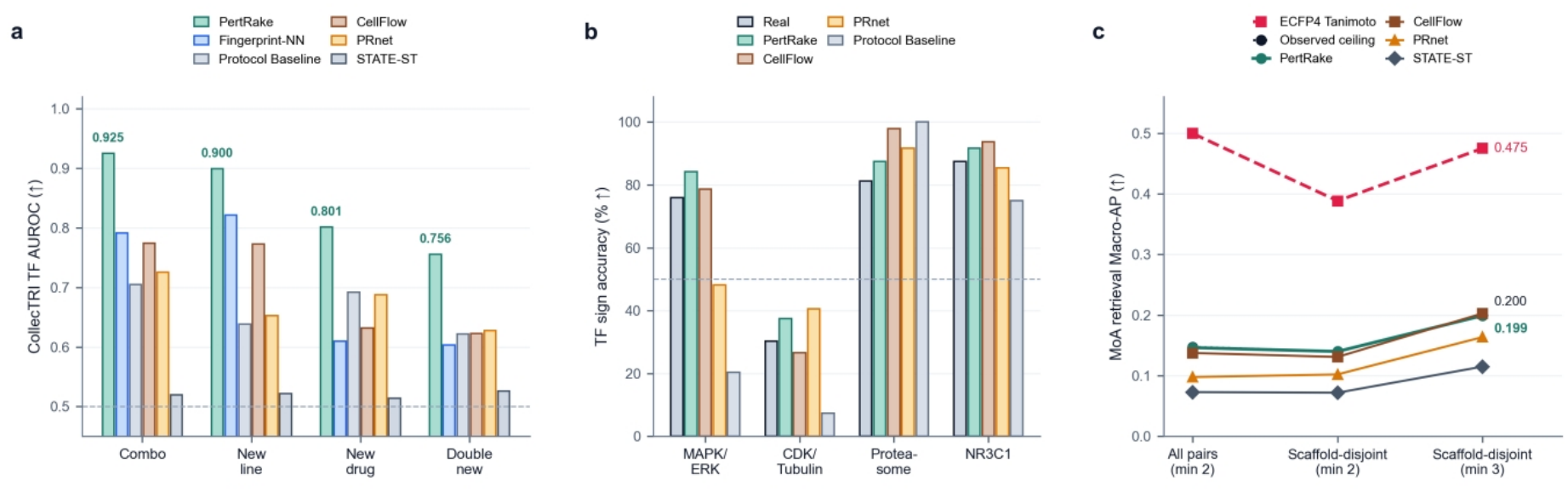
Directed CollecTRI transcription factor activity and mechanism retrieval sensitivity. **a**, Top 10% signed AUROC across 347 directed human CollecTRI transcription factor regulons over all 13,630 test conditions, with the dashed line marking the 0.50 chance level. **b**, Directional concordance across four representative mechanism and regulon cascades (MAPK/ERK, CDK/Tubulin, Proteasome, and NR3C1). **c**, Mechanism of action retrieval Macro-AP comparing all pairs against pairs excluding shared Bemis–Murcko scaffolds across minimum parent thresholds per class for PertRake, observed expression, and raw 2D ECFP4 Tanimoto similarity.

