## Supplementary Note for "PertRake: Calibrated Poisson raking enables efficient single-cell perturbation prediction"

¹ Department of Bioinformatics, College of Life Sciences, Zhejiang University, Hangzhou 310058, China.
² State Key Laboratory of Pharmaceutical Biotechnology, School of Life Sciences, Nanjing University, Nanjing 210023, China.
³ Zhejiang Key Laboratory of Multi-omics Precision Diagnosis and Treatment of Liver Diseases, Zhejiang University, Hangzhou 310058, China.
* Corresponding authors: ventson@zju.edu.cn; mchen@zju.edu.cn

### **Supplementary Note 1 | Dataset curation, gene axis construction, and data splitting**

#### **Tahoe-100M holdout design**

Quality filtering of the Tahoe-100M chemical perturbation atlas retained 48 cancer cell lines and 376 drug labels profiled across three concentrations of 0.05, 0.5, and 5.0 µM. Canonicalizing salt forms and stereoisomers consolidated these labels into 353 unique drug parents. Each eligible condition was defined by a unique plate, cell line, drug label, and dose combination with at least 100 treated cells and at least 100 matched same-plate, same-line DMSO control cells. Two drug labels are dual-component combinations, Sacubitril/Valsartan and Verteporfin. For these combinations, PertRake averaged per-component log1p ECFP4 count fingerprints, binary FCFP4 baselines took the bitwise union across components, and chemCPA averaged component RDKit physicochemical descriptors.

Independent holdout splits along both chemical and biological axes were generated using random seed 20261121:

- **Drug parent split.** The 353 drug parents were partitioned into 265 training, 44 validation, and 44 test parents. Parents were stratified by total observed cell count into eight equal strata and assigned sequentially to populate the validation and test folds, with the remainder assigned to training. All salt forms and stereoisomers of a given parent stayed in the same split.
- **Cell line split.** The 48 cell lines were partitioned into 36 training, 6 validation, and 6 test lines. Holdout candidates were required to cover at least 300 drug labels, while six core reference lines, A549, HT-29, SW480, C32, A-172, and BT-474, remained in training. Organs were ranked by descending holdout capacity with ties broken randomly. One line was sampled from each of the top six organs for validation. After updating organ capacities, the same procedure selected six test lines, leaving 36 training lines so that every held-out organ retained at least one line in training.
- **Unseen combination blocks.** Within the 36 training lines by 265 training parents grid, the 36 training lines were randomly divided into 12 disjoint blocks of three lines. Traversing blocks in ascending order of shared training parents, we sampled 20 unused parents without replacement that covered all three lines in a block and remained observed in training lines outside that block. The first 10 parents formed the validation combination split and the next 10 formed the test *Combo* split across all three doses, holding out 10 parents per training line and three lines per held-out parent.

**Tahoe-100M split sizes and observed cell counts**

| **Split** | **Conditions** | **Observed cells** | **Notes** |
| --- | --- | --- | --- |
| Training | 29,726 | 48,325,263 treated, 1,650,465 DMSO | 8,719 line and drug label pairs |
| Test *Combo* | 1,322 | 1,935,371 | Seen lines, seen parents, held-out pairs |
| Test *New line* | 5,762 | 9,958,991 | 6 held-out lines, seen parents |
| Test *New drug* | 5,562 | 8,720,462 | Seen lines, 44 held-out parents |
| Test *Double new* | 984 | 1,674,484 | 6 held-out lines, 44 held-out parents |

The two cross splits between validation and test axes were recorded for completeness and excluded from primary evaluation.

#### **Training-only 14,000-gene axis**

Feature selection started from the 36,446 Ensembl genes with non-zero counts across all 48 cell lines, defining a common detectable gene set without using perturbation labels or expression distributions:

- **10,000 highly variable genes (HVGs).** Up to 1,000 DMSO control cells were subsampled without replacement from each cell line and plate pool across the 36 training lines, totaling 462,203 cells. Among the 35,757 genes detected in at least 10 cells, Seurat v3 standardized variance was computed per plate, and the top 10,000 genes were selected by cross-plate median rank.
- **4,000 differentially expressed genes (DEGs).** Across all 29,726 training conditions, up to 500 treated cells and an equal number of matched same-plate, same-line DMSO control cells, totaling 14,251,725 treated cells, were normalized to CP10K. We then ran tie-corrected two-sided asymptotic Wilcoxon rank-sum tests with within-condition Benjamini–Hochberg correction and computed log2 fold changes as $\text{log}_{2}[(\bar{x}_{\text{pert}}+0.01)/(\bar{x}_{\text{DMSO}}+0.01)]$. Excluding the 10,000 HVGs, we selected 2,000 genes from shared responses with FDR < 0.05 and $|\text{log}_{2}FC|\geq0.5$ supported by at least two drug parents. Another 2,000 genes were chosen from context-specific responses that deviated by at least 1 $\text{log}_{2}$ unit from comparable parents in the same context. Every training parent (265 of 265) had dedicated response genes, with a median of 206 genes per parent.

### **Supplementary Note 2 | Model architecture, equations, baselines, and external adaptations**

#### **PertRake architecture and optimization**

**PertRake VAE.** Candidate biological modules were drawn from human Reactome pathways covering at least 20% of pathway genes with 5–400 matched genes on the 14,000-gene axis, together with MSigDB C3 transcription factor target sets containing 5–400 matched genes. Modules were greedily selected to maximize non-redundant gene coverage while capping pairwise overlap coefficient at 0.70. This procedure yielded $P=768$ modules comprising 78 Reactome pathways and 690 MSigDB C3 target sets, with 107,855 non-zero mask edges covering 9,002 of 14,000 genes (64.3%). This module collection is disjoint from the independent downstream evaluation gene sets, namely MSigDB Hallmark, Tirosh cell cycle signatures, NMF co-expression programs, and CollecTRI regulons, sharing Reactome only with the Open Targets pathway analysis in Fig. 6e.

PertRake VAE stores 7,400,671 parameters (7.40M). Its encoder uses a low-rank factorized trunk of widths 14,000, 256, 1,024, and 512 with LayerNorm, SiLU, and dropout 0.1, followed by posterior mean and log-variance heads from 512 to 1,024 units that split into 768 pathway latents and 256 residual latents. Skipping the log-variance head during deterministic mean encoding leaves 4,900,352 active encoder parameters (4.90M). The decoder and dispersion module combines 107,855 sparse masked pathway weights with zero off-mask leakage, a residual MLP of widths 256, 128, and 14,000, a 14,000-gene bias, and 14,000 gene-specific negative binomial inverse-dispersion parameters.

In the 16-model VAE ablation (Fig. 4d, Extended Data Fig. 5), three PertRake VAE seeds and 10 degree-preserving Random VAE models of 7.40M parameters each were compared against three unmasked Dense VAE models of 7,391,120 parameters (7.39M), matched within 0.13%. Dense VAE kept the identical 5.43M encoder paired with an unmasked low-rank decoder of widths 1,024, 128, and 14,000 plus gene bias and dispersion parameters, totaling 1,965,456 decoder parameters (1.97M).

**Population anchor.** Compound fingerprints were preprocessed by $\text{log}(1+c)$, training-only z-score standardization using population variance with floor ${10}^{-6}$, clipping to $[-10,10]$, and $L_{2}$ unit normalization. The cell encoder applies LayerNorm, linear projection, SiLU, dropout 0.25, and a residual MLP of width 512. The drug encoder projects fingerprints to 256 units with dropout 0.25 and additive Gaussian training noise of s.d. 0.05, followed by a residual MLP of width 512. The interaction network uses dropout 0.35, and the dose encoder maps four dose features through widths 4, 64, and 64. Asymmetric basal gate scalars were initialized at $c_{\pm}=0.15$ with floor ${10}^{-4}$ and $s_{0}=0.25$.

The anchor stores 14,958,292 parameters (14.96M), of which 13,347,028 (13.35M) are active at inference after omitting the 1,611,264-parameter auxiliary latent shift head. Combining all 7,400,671 stored VAE parameters with the anchor gives 22,358,963 stored parameters (22.36M) and 20,747,699 active inference parameters (20.75M). Excluding the 525,312-parameter VAE log-variance head during deterministic mean encoding leaves 20,222,387 active parameters (20.22M).

**PertRake parameter breakdown**

| **Module** | **Architecture** | **Stored parameters** | **Inference parameters** |
| --- | --- | --- | --- |
| VAE encoder trunk | Low-rank MLP, widths 14,000, 256, 1,024, 512 | 4,375,040 (4.38M) | 4,375,040 (4.38M) |
| VAE posterior heads | Mean and log-variance, 512 to 1,024 | 1,050,624 (1.05M) | 525,312 (0.53M) |
| VAE decoder and dispersion | 107,855 masked edges, residual MLP 256, 128, 14,000, bias, $\theta_{g}$ | 1,975,007 (1.98M) | 1,975,007 (1.98M) |
| Population anchor | Encoders, interaction block, four shift branches, auxiliary shift head | 14,958,292 (14.96M) | 13,347,028 (13.35M) |
| Combined PertRake | Stored VAE plus active anchor (or skipping VAE log-variance head) | 22,358,963 (22.36M) | 20,747,699 (20.75M) / 20,222,387 (20.22M) |

**PertRake training schedules and hyperparameters**

| **Component** | **Optimization and schedule** | **Regularization and selection** |
| --- | --- | --- |
| PertRake VAE | AdamW, peak LR 0.01, weight decay ${10}^{-5}$, 75-step linear warmup from 0.001 with step 1 at 0.00112, cosine decay to 0.001, batch size 2,560, 50 epochs, bf16, gradient clip 5.0 | Posterior Gaussian noise s.d. 0.05; $\beta_{\text{path}}=4\times{10}^{-4}$; $\beta_{\text{res}}=2\times{10}^{-3}$ with 160-step warmup; $\lambda_{\text{res}}={10}^{-4}$; $\lambda_{\text{align}}=100$ and 0 for Dense VAE; NB floors $\mu_{\text{NB}}\geq{10}^{-7}$ and $\theta_{g}\geq{10}^{-6}$; validated per epoch on 6 validation lines over 8 draws at seed 71942 with threshold ${10}^{-5}$ |
| Population anchor | AdamW, LR $3\times{10}^{-4}$, 100-step warmup, cosine decay, weight decay 0.10 on drug parameters and 0.01 elsewhere, gradient clip 1.0, EMA ceiling 0.995 with decay $\text{min}(0.995,(1+t)/(10+t))$, 45 epochs or 6,975 steps, seeds 42, 43, and 44 | Grouped triplet batches of 192 conditions across 8 contexts and 8 drugs; within-context drug mixup using $Beta(0.4,0.4)$ at $p=0.15$; within-drug cell line mixup at $p=0.10$ via log1p interpolation before closure; selected by the 7-metric population validation composite excluding SWD |

#### **Complete model equations and numerical implementation guards**

This subsection records the expanded equations and numerical guards summarized in Methods 4.2–4.4.

- **PertRake VAE clipping and residual penalty.** Posterior log-variances are clipped to $[-8,8]$, gene inverse dispersions are parameterized as $\theta_{g}=\text{exp}(\text{clip}_{[-12,12]}(\ell_{\theta,g}))$, and decoder logits are clipped to $[-20,20]$ before softmax:

$$q_{0}(z_{i})=\text{softmax}(\text{clip}_{[-20,20]}(z_{\text{path},i}(W_{\text{path}}\odot M)+f_{\text{res}}^{\text{VAE}}(z_{\text{res},i})+b_{\text{dec}}))$$

(S1)

The per-gene residual $L_{2}$ term in Methods equation (2) sums squared norms over all parameters of $f_{\text{res}}^{\text{VAE}}$, written as $\frac{\lambda_{\text{res}}}{G}\parallel\psi_{\text{res}}\parallel_{2}^{2}=\frac{\lambda_{\text{res}}}{G}\sum_{\vartheta\in params(f_{\text{res}}^{\text{VAE}})} \parallel\text{vec}(\vartheta)\parallel_{2}^{2}$. The pathway alignment loss is $\mathcal{L}_{\text{align}}(\mu_{\text{path}},T)=1-\frac{1}{|\mathcal{P}_{+}|}\sum_{p\in\mathcal{P}_{+}} r_{p}$ with batch pathway targets $T=\text{log}(1+{10}^{4}X/L)W_{\text{score}}$.

- **Population anchor fusion, four-branch shift, closure, and objective.** Cell context $h_{\text{cell}}$ and compound embedding $h_{\text{drug}}$ are fused via $h_{cd}=h_{\text{cell}}+h_{\text{drug}}+\text{Dropout}_{0.35}(f_{\text{int}}([h_{\text{cell}},h_{\text{drug}},h_{\text{cell}}\odot h_{\text{drug}}]))$ and concatenated with dose embedding $h_{\rho}$ to form $u=[h_{cd},h_{\rho}]$. Pre-gated gene log shifts sum a dose bias and four low-rank branches of ranks 64, 256, 128, and 64:

$$\begin{matrix} \Delta_{\text{raw}} & =b^{(k)}+f_{\text{bg}}(h_{\text{cell}},h_{\rho})W_{\text{bg}}+(g_{\text{dose}}^{(k)}\odot u_{\text{dir}}(h_{cd}))W_{\text{main}} \\ & +f_{\text{res}}^{\text{pop}}(u)W_{\text{res}}+(\sigma(f_{\text{dg}}(h_{\text{drug}},h_{\rho}))\odot u_{\text{drug}}(h_{\text{drug}}))W_{\text{drug}} \end{matrix}$$

(S2)

After applying the asymmetric basal gate on $b_{g}=\text{log}(1+\text{max}(\bar{x}_{g}^{\text{DMSO}},0))$ to obtain $y_{g}=\text{max}(0,b_{g}+\Delta_{g})$, linear inversion and simplex closure use the stable form $a_{g}=\text{exp}(y_{g}-m)(-\text{expm1}(-y_{g}))$ with $m=\text{detach}(\text{max}_{g}y_{g})$ and $A=\sum_{g=1}^{G} a_{g}$, falling back to normalized baseline or uniform proportions if $A=0$:

$$\hat{\pi}_{\text{pert},g}=\frac{a_{g}}{\text{max}(A, {10}^{-12})}$$

(S3)

The eight-term anchor objective is:

$$\begin{matrix} \mathcal{L}_{\text{pop}} & =\lambda_{\text{cp}}\mathcal{L}_{\text{CP10K}}+\lambda_{\text{w}}\mathcal{L}_{\text{w-log1p}}+\lambda_{\text{L1}}\mathcal{L}_{\text{log1p-L1}}+\lambda_{\text{dose}}\mathcal{L}_{\Delta\text{dose}} \\ & +\lambda_{\text{ds}}\mathcal{L}_{\text{drug-spec}}+\lambda_{\text{ls}}\mathcal{L}_{\text{line-spec}}+\lambda_{\text{pds}}\mathcal{L}_{\text{drug-PDS}}+\lambda_{z}\mathcal{L}_{\Delta z} \end{matrix}$$

(S4)

The eight weights are $(0.1, 2.0, 2.0, 1.5, 1.0, 1.0, 0.25, 1.0)$, and $\mathcal{L}_{\text{w-log1p}}$ weights genes by $w_{g}=1+6|\Delta y_{g}^{\text{true}}|$ prior to closure. Controlled anchor ablations in Extended Data Fig. 2 include Raw + ε + IPF with $\varepsilon={10}^{-6}$ and Linear Ridge + $Q_{0}$ + IPF with ridge penalty $\alpha=3\times{10}^{4}$.

- **Guarded Poisson-IPF readout.** With numerical floor $\epsilon={10}^{-12}$, column mean $\bar{q}_{g}^{(t-1)}=\frac{1}{N}\sum_{i=1}^{N} Q_{i,g}^{(t-1)}$, and row sum $s_{i}^{(t)}=\sum_{g=1}^{G} A_{i,g}^{(t)}$, each guarded raking step incorporates first-pass empty column imputation at $t=1$ and a zero-row fallback:

$$A_{i,g}^{(t)}=Q_{i,g}^{(t-1)}\frac{\hat{\pi}_{\text{pert},g}}{\text{max}(\bar{q}_{g}^{(t-1)},\epsilon)}+\mathbb{I}\left[ t=1\wedge\bar{q}_{g}^{(0)}=0 \right]\hat{\pi}_{\text{pert},g}$$

$$Q_{i,g}^{(t)}=\left\{ \begin{matrix} A_{i,g}^{(t)}/\text{max}(s_{i}^{(t)},\epsilon), & s_{i}^{(t)}\geq\epsilon\\ \hat{\pi}_{\text{pert},g}, & s_{i}^{(t)}<\epsilon\end{matrix} \right.$$

(S5)

Discrete Poisson sampling applies an analogous zero-count row fallback:

$$C_{i,g}\sim\text{Poisson}(L_{i}\tilde{Q}_{i,g}), Q_{i,g}^{\text{pois}}=\left\{ \begin{matrix} C_{i,g}/\sum_{g'=1}^{G} C_{i,g'}, & \sum_{g'=1}^{G} C_{i,g'}>0 \\ \tilde{Q}_{i,g}, & \sum_{g'=1}^{G} C_{i,g'}=0 \end{matrix} \right.$$

(S6)

#### **Deep baseline hyperparameters**

All deep baselines were trained across three random seeds (42, 43, and 44) and evaluated across three independent 256-cell sampling draws (71042, 71043, and 71044).

| **Model** | **Upstream version** | **Architecture and training hyperparameters** |
| --- | --- | --- |
| CellFlow | cellflow-tools 0.0.9 / 03bff12e | Trunk and decoder [1024, 1024, 1024], condition network [512, 256], 128-dim embedding, cosine LR $3\times{10}^{-4}$, weight decay ${10}^{-4}$, clip 1.0, EMA 0.005, 96,000 steps |
| PerturbNet–Morgan | commit e1375b2 | Stage 1 scVI: 32 latents, 256 hidden, LR ${10}^{-3}$, 48,000 steps. Stage 2 conditional normalizing flow: 256 hidden, depth 2, 64 embedding, LR ${10}^{-4}$, 64,000 steps |
| PRnet | commit f19174b | 256 hidden, 64 latent, 64 condition, 10 noise dims, 96,000 steps |
| chemCPA | commit 43e830e | 32 latents, 4 × 256 autoencoder, 3 × 128 adversary, 3 × 64 dose MLP, 4 × 128 drug encoder, adversary weight 25.0, covariate weight 10.0, LR ${10}^{-3}$, batch size 1,024, 120,000 steps |
| STATE-ST | commit 9bbfe78 | 512 hidden width, LR ${10}^{-4}$, 6,000 steps across 3 seeds. Extended sensitivity run on seed 42 at 96,000 steps (Extended Data Fig. 1c) |

#### **External dataset retraining adaptations**

On sci-Plex3, OP3, and MIX-Seq, PertRake kept the same PertRake VAE architecture on each dataset’s 2,000 training HVGs using the same greedy Reactome and MSigDB C3 module selection. Specifically, the VAE used first-layer rank 256, hidden widths [1024, 512], 768 masked modules plus 256 residual latents, a 128-unit residual decoder MLP, $\beta_{\text{res}}=2\times{10}^{-3}$, and $\lambda_{\text{align}}=100$. Each VAE was trained for 30 epochs with AdamW using batch size 256 and a learning rate decaying from $3\times{10}^{-3}$ to ${10}^{-4}$.

The population anchor retained 2,048-dim ECFP4 count inputs, asymmetric basal gating, and identical trunk widths. Concentration was encoded via $\text{log}_{10}(1+\text{dose}_{\text{nM}})$, generalizing Methods equation (3) to $K$ dose tiers. Anchors were trained for 4,200–6,000 steps with a learning rate decaying from $3\times{10}^{-4}$ to $3\times{10}^{-5}$ and early-stopping patience of 1,200 steps, evaluated across three seeds and three draws using [4, 4] Poisson-IPF.

**External dataset retraining specifications (2,000 training HVGs)**

| **Dataset** | **Masked modules and HVG coverage** | **VAE size** | **Control matching and dose setup** |
| --- | --- | --- | --- |
| sci-Plex3 | 70 Reactome + 698 C3, 99.35% | 2.69M | Same cell line; 4 dose tiers at 10, 100, 1,000, and 10,000 nM |
| OP3 | 43 Reactome + 725 C3, 80.1% | 2.68M | Matched by cell type, donor, plate, and row; single dose without adjacent dose loss |
| MIX-Seq | 62 Reactome + 706 C3, 99.4% | 2.70M | Matched by cell line and experiment; single dose without adjacent dose loss |

#### **Data scaling schedule**

In Fig. 2d, PertRake at seed 42 was evaluated across nested training subsets along three axes sharing the 14,000-gene axis. Drug parent subsets spanned 3, 13, 26, 66, 132, and 265 parents. Cell line subsets spanned 1 (SW480), 2, 4, 9, 18, and 36 lines, retraining the VAE, standardization statistics, and anchor for each subset. Drug and cell line pair subsets started from 265 pairs covering all 265 parents and 36 lines, equal to 3.27% of the 8,106 training pairs, and scaled up to 100%. For each subset, CellFlow selected its checkpoint among 48k, 72k, and 96k steps on the validation composite before three-draw test evaluation.

### **Supplementary Note 3 | Reference error constants, metric formulas, and evaluation cohorts**

#### **Protocol Baseline reference errors and bootstrap normalization**

For all four error metrics in Table 3, the scaling constant $B$ equals Protocol Baseline’s test error on the corresponding task:

| **Metric** | ***Combo*** | ***New line*** | ***New drug*** | ***Double new*** |
| --- | --- | --- | --- | --- |
| Population MAE | 0.04280 | 0.04180 | 0.04114 | 0.03916 |
| 64D PCA SWD | 0.18333 | 0.18284 | 0.17078 | 0.16528 |
| DEG RMSE | 0.43961 | 0.46296 | 0.40948 | 0.41256 |
| ΔDose RMSE | 0.09186 | 0.07871 | 0.08623 | 0.07413 |

Inside each of the 2,000 paired cluster bootstrap resamples (seed 20261130), Protocol Baseline’s reference error vector $B$ was recomputed on the resampled cohort before applying $S_{m}=\frac{100B}{B+E}$. Resampling jointly drew cell line and drug parent clusters on *Combo*, *New line*, and *Double new*, whereas on *New drug* it resampled the 44 unseen drug parent clusters with the 36 seen cell lines held fixed. Consequently, the composite 95% confidence interval column (Composite_CI95) in Supplementary Table 1 reflects baseline-normalized uncertainty. Because Protocol Baseline’s four error scores stay at 50.0 in every resample, its composite interval reflects Sign Acc and Line Spec r variation alone. Perturbing each metric weight in Table 3 by ±50% left PertRake ranked first across all four tasks.

#### **Exact definitions of 64D PCA SWD and floored Raking KL**

- **64D PCA Sliced Wasserstein Distance (SWD).** Given equal numbers $m_{c}$ of predicted and observed single-cell profiles projected into the training 64-dim PCA space, denoted $\hat{Z},Z\in\mathbb{R}^{m_{c}\times64}$, SWD averages 1D empirical Wasserstein-1 distances across $K=128$ random unit directions $v_{k}\in\mathbb{S}^{63}$ using sorted order statistics $(\cdot)_{(i)}$:

$$SWD(\hat{Z},Z)=\frac{1}{K}\sum_{k=1}^{K} \frac{1}{m_{c}}\sum_{i=1}^{m_{c}} \left| (\hat{Z}v_{k})_{(i)}-(Zv_{k})_{(i)} \right|$$

(S7)

- **Floored Raking KL divergence.** With numerical floor $\epsilon={10}^{-12}$ and terms with $\hat{\pi}_{\text{pert},g}=0$ set to zero, inference Raking KL between target proportions $\hat{\pi}_{\text{pert}}$ and control support mean $\bar{q}^{(0)}$ is defined as:

$$D_{\text{KL},\epsilon}(\hat{\pi}_{\text{pert}}, \bar{q}^{(0)})=\sum_{g=1}^{G} \hat{\pi}_{\text{pert},g}\text{log}\frac{\hat{\pi}_{\text{pert},g}}{\text{max}(\bar{q}_{g}^{(0)},\epsilon)}$$

(S8)

#### **Metric degeneracy rules**

For the Pearson correlation metrics Drug Spec r and Line Spec r, contexts whose true gene-wise standard deviation is at most ${10}^{-12}$ are marked missing, and predicted vectors with standard deviation at most ${10}^{-12}$ receive a score of 0. For Drug PDS, contexts with maximum absolute centered truth at most ${10}^{-12}$ are marked missing, and centered predictions with root-mean-square magnitude at most ${10}^{-12}$ receive a score of 0.5. For Sign Acc, DEGs with $|\Delta\bar{y}_{c,g}^{\text{true}}|>{10}^{-12}$ score 0.5 when $|\Delta^{\text{pred}}|\leq{10}^{-12}$, 1 for matching sign, and 0 for opposite sign.

#### **Mechanistic and ablation evaluation cohorts**

**Summary of stratified evaluation cohorts**

| **Cohort** | **Size** | **Composition and evaluation protocol** |
| --- | --- | --- |
| Validation *New line* raking grid (Fig. 5a) | 5,762 conditions | All 6 validation cell lines across 3 doses: HS-578T 964, NCI-H23 961, hTERT-HPNE 961, RKO 961, HepG2/C3A 958, and SK-MEL-2 957. Evaluated over 3 training seeds × 3 draws against validation SWD references. Hierarchical aggregation across plate, drug, dose, parent, and cell line yields $L_{1}=4.94\times{10}^{-7}$ and SWD = 0.1191 at [4, 4], differing from [6, 6] SWD by $8.3\times{10}^{-9}$. Unweighted 5,762-condition means yield $L_{1}=4.84\times{10}^{-7}$ and SWD = 0.1192 at [4, 4]. |
| Stratified *New line* mechanistic cohort (Extended Data Figs. 4, 7a–b) | 381 conditions | 6 unseen test lines: H4 60, HEC-1-A 65, LOX-IMVI 69, NCI-H1792 68, PANC-1 61, and SW1417 58. Covers 3 doses (0.05 µM 142, 0.5 µM 117, 5.0 µM 122), 106 drug parents across 116 labels and 11 mechanism families, and 97,436 real cells, all with $L_{i}<10,000$. Excluding 36 HDAC conditions yields the 345 non-HDAC subset in Extended Data Fig. 7a. Extended Data Fig. 7b evaluates seed 42 × 3 draws against split-half real cells, giving a real split-half floor of 0.0798 and PertRake $Q_{0}$ SWD of 0.1334. |
| Strong Q5 dispersion subset (Fig. 5c) | 121 conditions | Top-quintile Q5 *New line* conditions evaluated across 50 MSigDB Hallmark pathways over 3 seeds × 3 draws. |
| Sixteen-model VAE ablation (Fig. 4d, Extended Data Fig. 5) | 312,689 DMSO cells; 190 *New line* conditions | Baseline DMSO metrics cover all 6 unseen lines: H4 24,306, HEC-1-A 54,333, LOX-IMVI 52,427, NCI-H1792 42,864, PANC-1 95,259, and SW1417 43,500. Downstream perturbation metrics cover 190 Q1 and Q5 *New line* conditions using the frozen seed-42 anchor and [4, 4] Poisson-IPF. |
| Cross-line counterfactual ANOVA (Fig. 5e) | 1,080 combinations | 30 strong 5 µM drugs × 6 anchor lines × 6 DMSO control lines, running two-way ANOVA per anchor line. Error bars denote s.d. across the 6 anchor lines. |
| Variance reduction control subset (Extended Data Fig. 2c–f) | 1,271 conditions | Stratified complete three-dose grids: *Combo* 307, *New line* 342, *New drug* 310, and *Double new* 312. |
| Split-half error budget (Fig. 5f) | 4,238 conditions | All 1,322 *Combo* and 984 *Double new*, 984 conditions from the 6 seen lines with highest parent coverage in *New drug*, and 948 conditions from up to 44 randomly sampled full-6-line parents in *New line*. |

The 11 mechanism families in the 381-condition stratified *New line* cohort comprise DNA damage and synthesis (40), nuclear receptor (39), RTK kinase (39), MAPK/MEK/ERK (38), microtubule and mitosis (37), CDK and cell cycle (36), epigenetic HDAC (36), PI3K/AKT/mTOR (36), proteasome and HSP90 (36), other annotated mechanisms (31), and unannotated compounds (13).

For the split-half error budget in Fig. 5f, we also tested the 3,763 conditions containing at least 512 real cells, providing 256 cells per half across 1,083 *Combo*, 889 *New line*, 854 *New drug*, and 937 *Double new* conditions. Across the 3-seed × 3-draw mean, anchor excess-SWD shares were 24.3%, 42.3%, 69.9%, and 69.7%, closely matching the 23.9%, 43.3%, 69.9%, and 69.7% observed across all 4,238 conditions and the 24.2%, 43.3%, 70.0%, and 69.3% on seed 42 alone.

#### **Representative CollecTRI mechanism and regulon cascades**

In Extended Data Fig. 8b, directional concordance was evaluated across four canonical cascades:

- **MAPK/ERK.** 108 conditions and 4 drug parents with expected sign −1, evaluated on MYC, EGR1, FOS, ELK1, ETV4, and FOSL1.
- **CDK/Tubulin.** 192 conditions and 9 drug parents with expected sign −1, evaluated on E2F1, E2F4, FOXM1, MYBL2, and E2F2. Mitotic arrest from microtubule inhibitors elevates G2/M factors, yielding 30.2% observed concordance.
- **Proteasome.** 48 conditions and 3 drug parents with expected sign +1, evaluated on ATF4, NFE2L2, XBP1, HSF1, and DDIT3. Uniform stress activation also yields high baseline concordance.
- **NR3C1.** 96 conditions and 5 drug parents with expected sign +1, evaluated on NR3C1.

#### **Single-call A800 latency breakdown**

Inference timing was measured synchronously on an idle NVIDIA A800 80GB PCIe GPU at batch size 1 across 50 CUDA-synchronized runs after warmup, generating 256 cells across 14,000 genes (Extended Data Fig. 1b, Table 2). With cached $Q_{0}$, PertRake required a median of 2.56 ms (IQR 2.55–4.06 ms), including 1.48 ms (IQR 1.22–2.96 ms) for the population anchor forward pass and [4, 4] Poisson-IPF. Cold-start execution from raw DMSO counts added the 4.90M active VAE encoder, baseline summarization, and 1.98M decoder, totaling 3.46 ms (IQR 3.37–5.66 ms) for 256 raw cells and 4.18 ms (IQR 4.14–6.26 ms) for 1,000 raw cells, compared with 63.63 ms for CellFlow.

### **Supplementary Note 4 | Software environment**

All analyses were performed in Python 3.10.12 using PyTorch 2.7.0 (CUDA 12.6), NumPy 1.26.4, SciPy 1.13.1, scikit-learn 1.9.1, RDKit 2025.03.6, AnnData 0.10.9, and Scanpy 1.10.3.
